# Growth-limited leader–follower evolutionary games reveal regime-dependent treatment trade-offs

**DOI:** 10.64898/2026.12.18.775189

**Authors:** Somiya Rauf, Bin Zhang, Isaac E. Robinson, Janna K. Mouw, Adam I. Marcus, Yi Jiang

## Abstract

Collective invasion in solid tumors frequently relies on synergistic interactions between phenotypically distinct leader and follower subpopulations. However, the influence of such subtype interactions on tumor growth, metastatic potential and treatment response is poorly understood. Here, we develop a two-phenotype evolutionary game framework in which the growth of leaders and followers is governed by both intrinsic fitness and cross-type support. This framework maps measurable growth and interaction rates onto canonical evolutionary games: Snowdrift, Harmony, Coordination, and Prisoner’s Dilemma, each associated with characteristic equilibrium subtype compositions and tumor-level behavior. Shared growth limitation slows selection as the population saturates. We use the model to compare hypothetical interventions that target leader growth, follower growth, and bidirectional support across all four regimes. The analysis reveals regime-dependent trade-offs between minimizing tumor burden and suppressing the leader population. While some regimes permit both goals to be achieved with a single intervention, others require combination therapies. We demonstrate this framework by fitting the model to in vitro mono- and co-culture growth data of H1299 non-small cell lung cancer leader and follower cells with and without TGF-*β*1, at three seeding ratios. Interaction parameters are practically identifiable, and the model predicts held-out seeding ratios data. In both conditions, followers take over: the full-time course gives a Prisoner’s Dilemma, and excluding the first day gives a Coordination game whose threshold exceeds every observed leader fraction. Under both fits, suppressing follower growth is the preferred single intervention under the combined objective, but it can increase the absolute number of leaders. The preferred complementary intervention depends on the inferred interactions. TGF-*β*1 affects leader population by lowering its growth rate, strengthening selection against leaders, and limiting this increase.

**Author summary:** Tumors that invade collectively contain leader cells that create paths through surrounding tissue and follower cells that proliferate and make up most of the tumor. Treatments that shrink the tumor may leave behind a population enriched in leaders, which are associated with invasion. We describe these two cell types as players in an evolutionary game, where the growth of each subtype depends on interactions with its own and the other subtype. Four payoff parameters, estimated from growth experiments, classify the interactions into one of four classical games, each with distinct long-term subtype compositions and treatment responses. We fitted the model to lung cancer cell growth data, with leader and follower cells grown separately and together, in the presence and absence of TGF-*β*1. Under both conditions, followers become dominant. Reducing follower growth produces the greatest reduction in tumor size, but an additional treatment targeting leaders is needed to prevent an increase in leader abundance. TGF-*β*1 suppresses leader growth, strengthening selection against leaders. As the tumor approaches its carrying capacity, evolutionary selection slows, which may explain why some leaders persist. The model helps identify treatment strategies that reduce tumor size without enriching invasive leader cells.

## Introduction

Metastasis accounts for most cancer-related deaths, and collective invasion is a major route of tumor cell dissemination [1]. Leader and follower cells perform complementary roles: leaders are more migratory and invasion-competent, while followers are more proliferative and expand the tumor bulk [1, 2, 3, 4]. These distinct roles create a therapeutic trade-off, as treatment may reduce tumor burden while enriching invasion-associated leader cells.

During collective invasion, leader cells interact with the microenvironment, remodel the extracellular matrix, and create paths for follower cells [1, 5, 6]. Intercellular signaling allows a small leader population to influence the behavior of the larger invading collective [3, 7]. Changes in leader abundance or proportion may therefore affect collective invasion even when total population size changes only modestly. We consequently consider tumor burden and leader composition as distinct treatment outcomes. However, leader abundance is not a direct measure of invasion or metastatic potential. It reflects the prevalence of an invasion-associated phenotype, whose functional consequences must be assessed through direct measurements of collective invasion.

Leader–follower interactions depend on the microenvironment and can change in response to signaling [3, 4, 5, 6, 8]. Experimental evolutionary game studies in non-small cell lung cancer (NSCLC) have also shown that treatment and microenvironmental conditions can change the game governing cancer cell interactions [9].

Previous mathematical models have examined how cooperation and competition between NSCLC leader and follower cells affect population dynamics. Haney et al. [10] developed a modified Lotka–Volterra model incorporating intercellular signaling, resource competition, and invasion-associated feedback, identifying critical transitions in leader–follower dynamics. However, how these interactions determine evolutionary stability and treatment-induced changes in population composition remains less understood. Here, we use evolutionary game theory to classify leader–follower interactions and ask which treatments, alone or in combination, can reduce tumor burden while suppressing invasion-associated leader cells, and how these outcomes depend on the game type.

We develop a two-phenotype evolutionary game model calibrated to experimental growth data. Instead of assuming a particular game, we estimate the payoff structure from monoculture and co-culture measurements. Monoculture growth data estimate within-subtype payoffs, while measurements of total population size and leader fraction in mixed cultures estimate cross-type payoffs. The four payoff parameters (*α, β, γ, δ*) classify the system into one of four evolutionary games: Snowdrift, Harmony, Coordination, or Prisoner’s Dilemma.

We apply the model to H1299 NSCLC leader–follower cultures with and without TGF-*β*1 [3]. Co-cultures seeded at three leader:follower ratios (1:1, 1:2, and 1:5) are fitted jointly. We assess predictive performance using leave-one-ratio-out cross-validation, predicting each ratio from the other two. Under both experimental conditions, the model predicts follower dominance for all observed initial compositions. Fitting the full time course yields a Prisoner’s Dilemma, whereas excluding the first day yields a Coordination game in which all observed compositions lie within the follower basin of attraction. TGF-*β*1 primarily reduces intrinsic leader growth, strengthening selection against leaders without changing the predicted evolutionary outcome. Under both fits, suppressing follower growth is the most effective single intervention for reducing tumor burden, while the choice of a complementary intervention depends on whether followers promote or inhibit leader growth.

### Game regimes predict long-term leader–follower dynamics

We model the tumor ecosystem as a two-phenotype system consisting of leader cells (*L*) and follower cells (*F*). Leaders are associated with invasion and migration, whereas followers are more strongly associated with proliferative expansion of the tumor bulk. Each phenotype has an intrinsic per-capita growth rate, and each can also affect the other through cross-type interactions.

We denote by *α* the effective payoff from leaders to leaders, and by *δ* the effective payoff from followers to followers. In the monoculture limits, these quantities correspond to the observed net growth rates of leader-only and follower-only populations, respectively. We denote by *β* the effective payoff to leaders in the presence of followers and by *γ* the effective payoff to followers in the presence of leaders. The effects of heterotypic interactions on growth are determined relative to the corresponding within-subtype payoffs: increasing the follower fraction enhances leader fitness when *β > α* and reduces it when *β < α*, whereas increasing the leader fraction enhances follower fitness when *γ > δ* and reduces it when *γ < δ* (Fig. 1). These effective interaction terms summarize the combined outcome of multiple biological processes, including paracrine signaling, microenvironmental remodeling, and competition for nutrients or oxygen.

**Figure 1:**
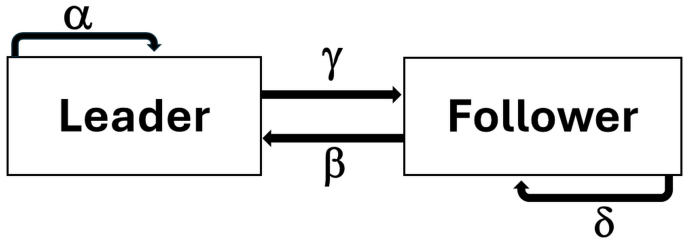
Pairwise payoff structure of the leader–follower evolutionary game. Payoffs *α* and *δ* represent within-subtype interactions, while *β* and *γ* represent follower-to-leader and leader-to-follower payoffs, respectively. Heterotypic interactions can enhance or suppress growth depending on their magnitudes relative to the corresponding within-subtype payoffs.

Over the time scale of the growth assays considered here, we assume that the population is well mixed. Let 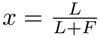 denote the leader fraction, so that 1 − *x* is the follower fraction. The frequency-dependent fitnesses of the two phenotypes are

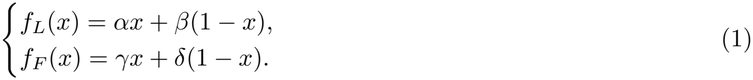

We assume that leaders and followers share the same space and resources and therefore experience a common carrying capacity *K*:

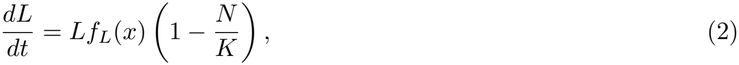

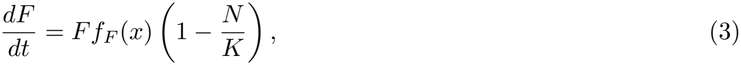

where *N* = *L* + *F*. Rewriting the model in terms of the total population *N* and leader fraction *x* gives

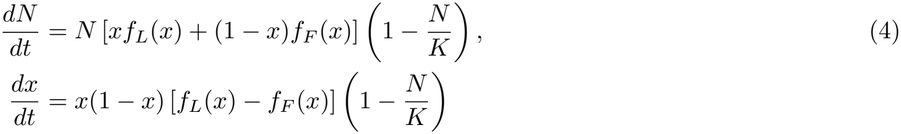

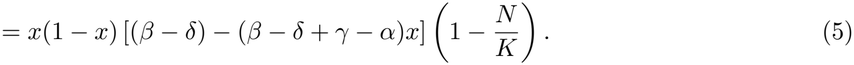

Thus, total population growth is determined by the mean fitness of the two phenotypes, whereas changes in composition are determined by their fitness difference. The composition equation has the boundary equilibria *x* = 0 and *x* = 1, corresponding to all-followers and all-leaders populations. When *β* + *γ* − *α* − *δ*≠ 0, an interior replicator equilibrium is

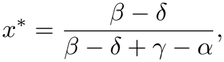

which is biologically relevant only when 0 *< x*^*∗*^ *<* 1. The interior equilibrium is stable in the Snowdrift regime and unstable in the Coordination regime (Supplementary Fig. S1).

For *N < K*, the factor (1 − *N/K*) is positive and therefore does not change the direction of selection; it only changes how quickly the composition evolves in physical time. As the population approaches the carrying capacity, however, (1 − *N/K*) becomes increasingly small and compositional change slows. At *N* = *K*, this factor is zero, so both population growth and compositional change stop. Consequently, the population does not necessarily have enough time to reach the replicator equilibrium *x*^*∗*^. Instead, the leader fraction can become effectively frozen at the value reached when population growth saturates. At *N* = *K* every composition is stationary, so the saturated states form a continuum {(*K, x*) : 0 ≤ *x* ≤ 1} rather than isolated fixed points: the game sets the direction of selection and its attractor, while the remaining growth capacity sets how closely the population approaches it. This compositional freezing is a consequence of the assumed shared density factor, which suppresses proliferation and selection equally; if density dependence acted additively on per-capita fitness, composition could continue to change at carrying capacity.

This effect can be described more clearly by introducing an evolutionary time

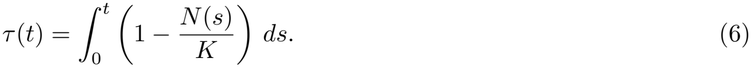

Because *dτ/dt* = 1 − *N/K*, the common density-dependent factor is absorbed into *τ*, giving

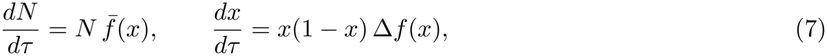

where 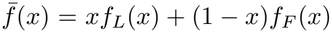 is the mean population fitness and Δ*f* (*x*) = *f*_*L*_(*x*) − *f*_*F*_ (*x*) is the fitness difference.

In evolutionary time, the leader fraction therefore follows the standard replicator dynamics. The important difference is that only a finite amount of evolutionary time is available before the population saturates. This holds whenever the mean fitness stays positive along the trajectory, 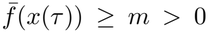, which gives *τ*_*∞*_ ≤ *m*^*−*1^ ln(*K/N*_0_); if treatment drives 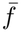 to zero or below, the population no longer approaches *K* and the argument does not apply. As *N* → *K*, the evolutionary clock slows and approaches a limiting value *τ*_*∞*_. The realized long-term leader fraction is therefore

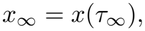

rather than necessarily the replicator equilibrium *x*^*∗*^. The final composition depends on the payoff matrix, the initial leader fraction *x*_0_, and the amount of population growth available between *N*_0_ and *K*. A larger available evolutionary time allows the system to approach its replicator equilibrium more closely, whereas earlier saturation can freeze the composition before convergence. The corresponding analytical relationship between *τ*_*∞*_, population growth and the convergence rate is derived in supplementary material.

This growth-limited evolutionary time provides a third mechanism, in addition to game-regime crossing and basin crossing, through which treatment can alter the observed leader–follower composition.

This formulation in Eq. 5 maps naturally onto a 2 × 2 evolutionary game payoff matrix,

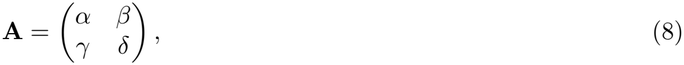

in which diagonal terms represent intrinsic growth and off-diagonal terms represent cross-type effects. Depending on the relative magnitudes of *α, β, γ, δ*, the system falls into one of four canonical regimes: Snowdrift, Harmony, Coordination, or Prisoner’s Dilemma (Table 1) [11, 12]. These regimes determine the qualitative long-term ecological outcome, including coexistence, bistability, or extinction of one phenotype, and therefore provide a compact framework for interpreting growth dynamics and treatment trade-offs.

**Table 1:** Classification of leader–follower evolutionary games based on payoff inequalities. Following the sign-based classification [11], the signs of *β − δ* and *γ − α* determine mutual invasibility and evolutionary stability, with interior equilibrium *x*^*∗*^ = (*β − δ*)*/*[(*β − δ*) + (*γ − α*)]. The Prisoner’s Dilemma class includes all follower-dominant games (*β < δ, γ > α*), distinguishing the classical Prisoner’s Dilemma (*γ > α > δ > β*) from the closely related Deadlock game (*δ > α*) [13, 14].

| Game type | Payoff condition | Evolutionary attractor | Biological interpretation |
|---|---|---|---|
| Snowdrift | *β* > *δ*, *γ* > *α* | 0 < *x*<sup>\*</sup> < 1 | Stable leader–follower coexistence |
| Harmony | *β* > *δ*, *γ* < *α* | *x* = 1 | Leader dominance |
| Coordination | *β* < *δ*, *γ* < *α* | *x* = 0 or *x* = 1 | Bistability; initial-condition dependent |
| Prisoner’s Dilemma | *β* < *δ*, *γ* > *α* | *x* = 0 | Follower dominance |

To illustrate these possibilities, we fix the intrinsic growth rates *α* = 0.4 and *δ* = 0.6, and vary *β* and *γ*, which lead to the four regimes shown in Table 1 and their corresponding trajectories in Figure 2. Over long time, in Snowdrift game (Figure 2A), leaders and followers coexist at a stable equilibrium as a heterogeneous population with leader fraction *x*^*∗*^. In Harmony (Figure 2B), leaders dominate and followers are extinct. In Coordination game (Figure 2C), the final state depends on the initial composition; either the leader or follower can dominate depending on where the system starts. In Prisoner’s Dilemma (Figure 2D), followers dominate, and the leader population declines to extinction. Thus, the same minimal model can generate coexistence, bistability, or competitive exclusion, depending only on the balance of intrinsic growth and cross-type interactions. Note, however, that compositional change requires population growth: if the population reaches *K* before the composition has converged, the leader fraction stops changing at that point, regardless of the game.

**Figure 2:**
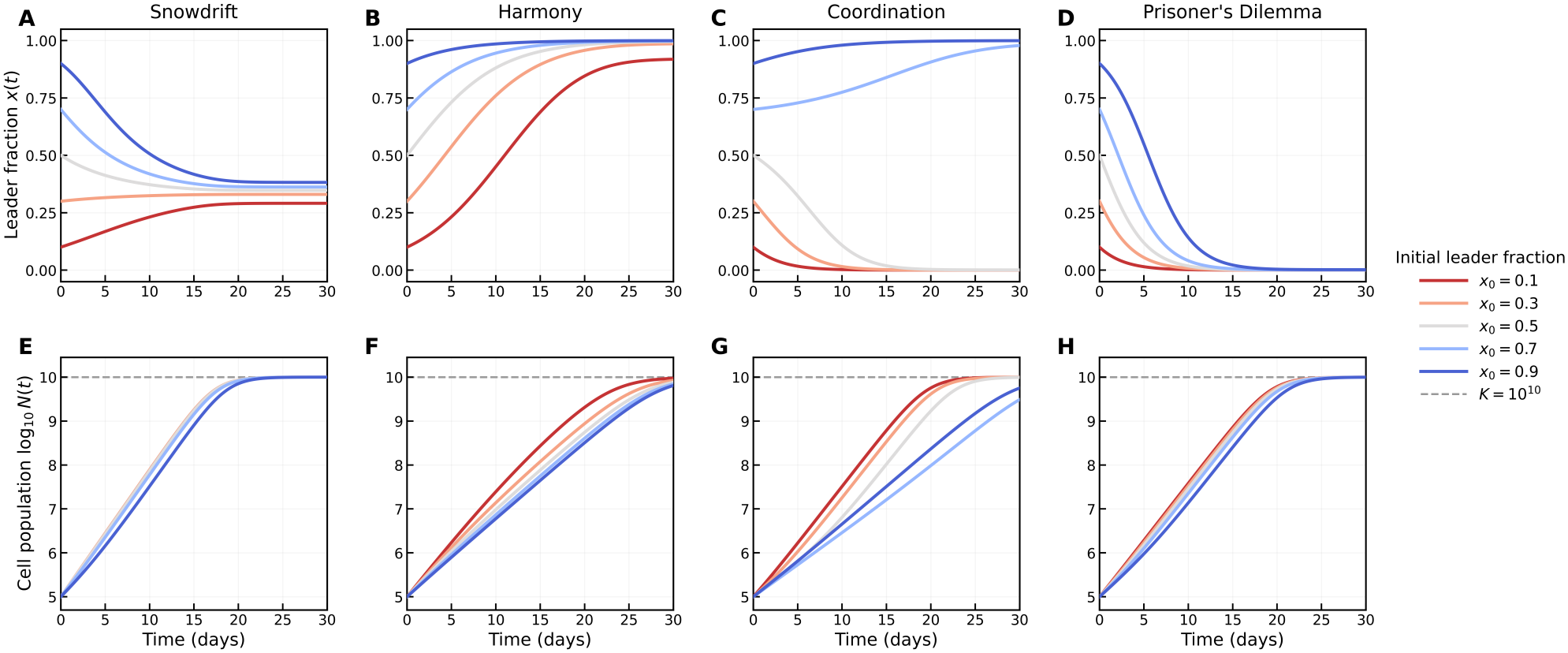
Leader–follower dynamics across four game regimes. Time courses of leader fraction *x*(*t*) (left column) and total cell population log_10_ *N* (*t*) (right column) for the growth-coupled model, integrated from *N* (0) = 10^5^ cells with carrying capacity *K* = 10^10^ (dashed gray line, right column). Curves correspond to different initial leader fractions *x*_0_. **A**. Snowdrift (*β* = 0.8, *γ* = 0.8): leaders and followers coexist at the interior equilibrium *x*^*∗*^ = 0.33. **B**. Harmony (*β* = 0.8, *γ* = 0.2): leaders dominate. **C**. Coordination (*β* = 0.2, *γ* = 0.2): the outcome is bistable, with trajectories starting above the unstable threshold *x*^*∗*^ = 0.67 (unstable fixed point) converging to leader dominance and those below it to follower dominance. **D**. Prisoner’s Dilemma (*β* = 0.2, *γ* = 0.8): followers dominate and leaders decline to extinction. In all cases *α* = 0.4 and *δ* = 0.6. As evolution is coupled to growth, composition change slows as the population approaches *K*; trajectories not yet converged by *T* = 30 days are frozen near their state at saturation rather than at their asymptotic equilibrium. *Note that N* (*t*) *is plotted on a logarithmic scale, so visual proximity to the carrying capacity K may overstate the actual proximity to capacity. At T* = 15 *days, the populations range from approximately* 0.8% *to* 17% *of K*.

We show that the games can transition into another as the parameters change (Supplementary Figure S2C). However, on the boundary of Prisoner’s Dilemma and Snowdrift, as well as Prisoner’s Dilemma and Coordination, the game remains Prisoner’s Dilemma. Similarly, Harmony dominates along its boundaries with Snowdrift and Coordination (supplementary Figure S3). Because the relative magnitudes of intrinsic growth and cross-type effects are not known a priori, the model can occupy any of the four canonical game regimes in principle. We examine how *α, β, γ, δ* values impact leader fraction (invasion potential) and cell population (tumor burden) (Supplementary Figure S2 A,B).

### Game Theoretic Analysis of Therapy Trade-Offs in Leader–Follower Tumor Dynamics

We next use the evolutionary game framework to compare idealized perturbations of individual components of the payoff matrix. Rather than representing drug-specific predictions, these interventions define four parameter-level perturbation classes: *R*_*x*_*α*, which reduces leader intrinsic growth; *R*_*x*_*β*, which reduces follower support to leaders; *R*_*x*_*γ*, which reduces leader support to followers; and *R*_*x*_*δ*, which reduces follower intrinsic growth. Treatment strength is represented by the normalized dose

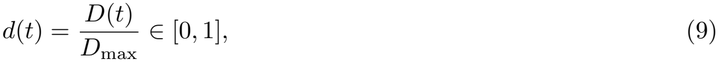

where *D*(*t*) is the administered dose, *D*_max_ is the maximum modeled dose, *d*(*t*) = 0 denotes no treatment, and *d*(*t*) = 1 denotes maximum treatment. A perturbation of a payoff entry *p* is implemented as *p* → (1 − *d*)*p*; for example, targeting follower intrinsic growth gives *δ* → (1 − *d*)*δ*. The notations *R*_*x*_*α, R*_*x*_*β, R*_*x*_*γ*, and *R*_*x*_*δ* therefore refer to perturbations of the corresponding payoff entries rather than to specific therapeutic agents.

To evaluate treatment performance, we consider two competing objectives. Reduction in total cell population serves as a proxy for control of tumor burden and is defined at time *T* as

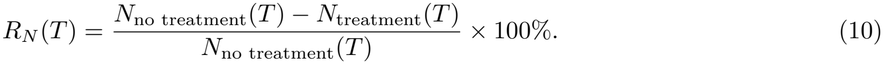

We additionally use the residual leader fraction *x*(*T*) as a proxy for invasion potential, because leader-enriched populations are associated with stronger invasive behavior [7, 4, 15]. The corresponding leader-suppression score is *S*_*L*_(*T*) = 1 − *x*(*T*). We combine the two objectives as

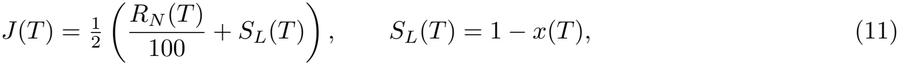

where *R*_*N*_ (*T*) is expressed in percent, so that both objectives lie in [0, 1] and contribute equally, and *J* (*T*) ∈ [0, 1].

Across the four game regimes, the perturbations reveal a consistent ecological trade-off. Reducing follower fitness through *R*_*x*_*γ* or *R*_*x*_*δ* can strongly suppress total population growth, but may simultaneously increase the relative fitness of leaders and thereby enrich the leader population. In contrast, *R*_*x*_*α* and *R*_*x*_*β* act directly against leader fitness and therefore more effectively suppress leaders, but can provide weaker control of total population burden. Treatment performance consequently depends on both the baseline game and the ecological state created as treatment strength increases.

The resulting trade-offs are shown in Fig. 3, where *S*_*L*_(*T*) is plotted against *R*_*N*_ (*T*) for each perturbation. Movement toward the upper-right corner corresponds to simultaneous improvement in population reduction and leader suppression. Because the untreated evolutionary dynamics differ among games, the untreated frozen composition is also regime dependent, with *S*_*L*_(*T*) ranging from 0.05 in Harmony to 0.997 in Prisoner’s Dilemma.

In Snowdrift, *R*_*x*_*β* provides the strongest balance between the two objectives (*d* = 1: *R*_*N*_ = 71.2%, *S*_*L*_(*T*) = 1, *J* = 0.86). As *β* is reduced, the boundary *β* = *δ* is reached at *d*^*∗*^ = 0.25, after which *β < δ* and the system enters Prisoner’s Dilemma. Leaders are then competitively excluded and the remaining population grows at the follower rate *δ*. By comparison, *R*_*x*_*γ* and *R*_*x*_*δ* produce larger population reductions at maximum dose (97.4% and 84.1%, respectively) but enrich leaders, yielding *S*_*L*_(*T*) = 0.004 and 0.336. Thus, the perturbation producing the greatest reduction in population burden need not produce the most favorable evolutionary composition.

**Figure 3:**
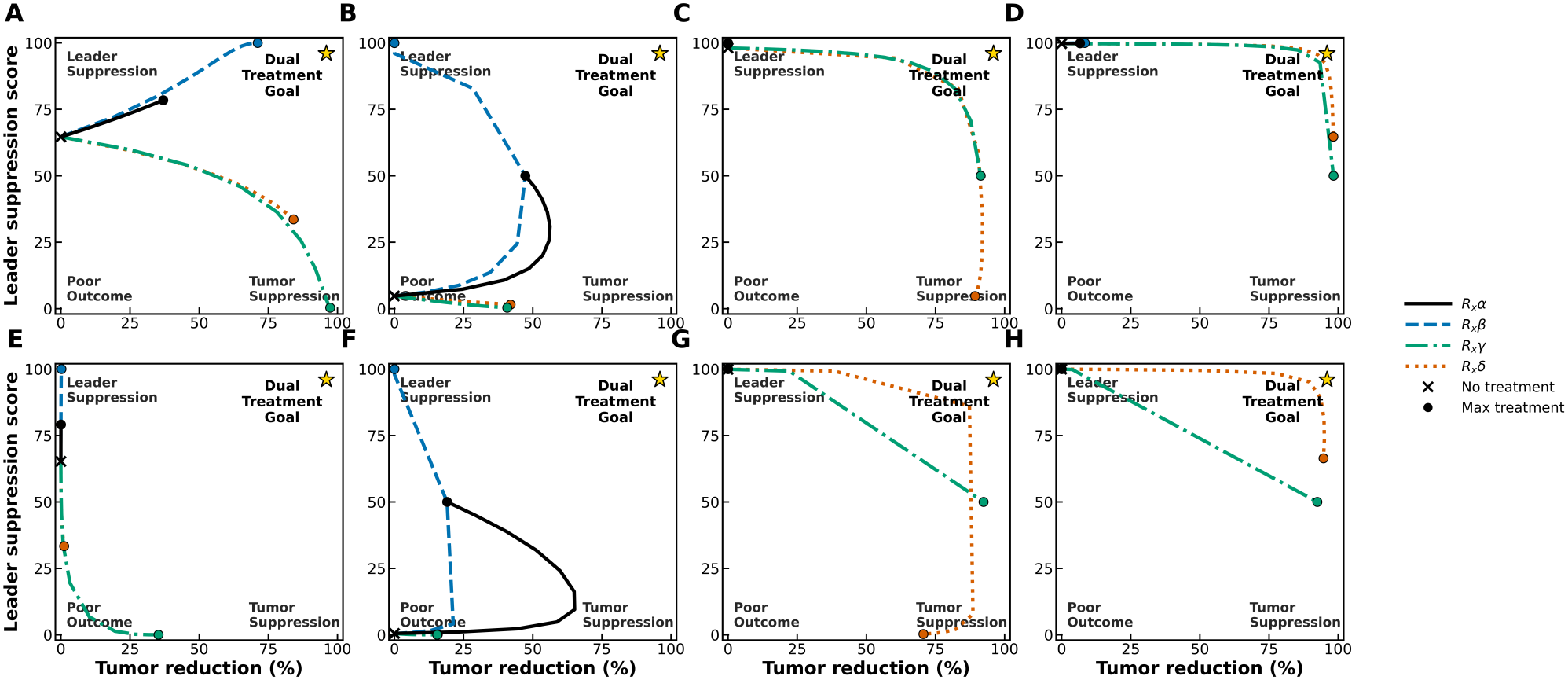
Treatment trade-offs between tumor reduction and leader suppression across game regimes and treatment horizons. Each curve shows the response to increasing treatment strength for one payoff-targeting perturbation, simulated using the growth-coupled model from *N* (0) = 10^5^ cells and initial leader fraction *x*(0) = 0.5, with carrying capacity *K* = 10^10^ cells. The *x*-axis shows population reduction, *R*_*N*_ (*T*), and the *y*-axis shows leader suppression, *S*_*L*_(*T*) = 1 *− x*(*T*); outcomes toward the upper-right therefore combine greater population reduction with stronger leader suppression. Crosses denote the untreated baseline, filled circles denote the maximum modeled dose (*d* = 1), and the golden star indicates the idealized dual-objective goal. **A–D**, Responses at *T* = 15 days for **A**, Snowdrift (*β* = 0.8, *γ* = 0.8); **B**, Harmony (*β* = 0.8, *γ* = 0.2); **C**, Coordination (*β* = 0.2, *γ* = 0.2); and **D**, Prisoner’s Dilemma (*β* = 0.2, *γ* = 0.8). At this horizon, untreated populations remain below carrying capacity (*N* (*T*)*/K ≤* 0.17), allowing *R*_*N*_ (*T*) to resolve treatment-induced differences in population burden. **E–H**, Corresponding responses at *T* = 30 days. At the longer horizon, treated and untreated populations move toward the common carrying capacity, reducing *R*_*N*_ (*T*) even when treatment continues to delay population growth. The qualitative compositional responses remain more persistent. In all panels, *α* = 0.4 and *δ* = 0.6. High-dose reversals arise when treatment changes the underlying game regime or, when Coordination is involved, shifts the basin boundary relative to the initial leader fraction.

Harmony illustrates why crossing a game boundary is not sufficient to predict the treatment outcome. Here, *R*_*x*_*β* crosses *β* = *δ* at *d*^*∗*^ = 0.25 and moves the system into Coordination. Immediately after this transition, however, the unstable interior equilibrium remains below the initial leader fraction: at *d* = 0.3, *x*^*∗*^ = 0.17 *< x*(0) = 0.5, so the trajectory remains in the leader basin and *x*(*T*) = 0.86. The outcome changes only when the moving threshold crosses the initial condition, which occurs at *d*_*b*_ = 0.5. Beyond this basin-switching dose, followers are selected and leaders are suppressed. The surviving population then grows primarily at the follower rate *δ* = 0.6, rather than the leader rate *α* = 0.4, causing the population reduction to decline again at high dose. Consequently, no single perturbation simultaneously maximizes both objectives in Harmony; the largest combined score is obtained for *R*_*x*_*β* at *d* = 0.58 (*J* = 0.56).

In Coordination and Prisoner’s Dilemma, low-to-intermediate *R*_*x*_*δ* produces favorable values of both objectives. In Coordination, *d* = 0.18 gives (*R*_*N*_, *S*_*L*_) = (80.4%, 0.86) and *J* = 0.83, whereas in Prisoner’s Dilemma, *d* = 0.43 gives (*R*_*N*_, *S*_*L*_) = (93.6%, 0.95) and *J* = 0.94. *R*_*x*_*γ* performs comparably, reaching *J* = 0.83 at *d* = 0.77 and *J* = 0.93 at *d* = 0.88, respectively, but only at much higher doses. The high-dose reversal of *R*_*x*_*δ*, however, occurs through different mechanisms in the two regimes. Coordination is bistable at baseline, and the basin boundary is crossed before the game boundary: *x*^*∗*^(*d*) falls below *x*(0) = 0.5 at *d*_*b*_ = 1*/*3, after which leaders increasingly dominate (*x*(*T*) = 0.65 at *d* = 0.4 and 0.79 at *d* = 0.5). The later transition to Harmony at *d*^*∗*^ = 0.67 removes the remaining follower basin but does not initiate the reversal. Prisoner’s Dilemma is monostable, so no corresponding basin switch occurs before the regime transition. The response changes at *d*^*∗*^ = 0.67, where the system enters Snowdrift and leaders recover toward the interior equilibrium *x*^*∗*^ = 1*/*3. Thus, sufficiently strong follower-targeted treatment can recreate ecological conditions that permit leader persistence, making an intermediate rather than maximal dose favorable for balancing the two objectives.

These outcomes can be organized by distinguishing the regime-transition dose *d*^*∗*^ from the basin-transition dose *d*_*b*_. Because each perturbation rescales one payoff entry, a regime boundary is crossed when the perturbed entry becomes equal to its fixed counterpart. The corresponding closed-form values of *d*^*∗*^ are summarized in Table 2. A valid crossing *d*^*∗*^ ∈ (0, 1) exists only when the targeted entry initially lies on the larger side of the relevant payoff inequality; consequently, exactly two of the four single-entry perturbations can cross a regime boundary from any given baseline game.

**Table 2:** Regime-transition thresholds for single-agent perturbations. Each perturbation *p →* (1 *− d*)*p* rescales one payoff entry and can invert only the regime boundary associated with that entry. Equating the perturbed entry with its fixed counterpart gives the crossing dose *d*^*∗*^. A valid interior crossing exists only when the targeted entry initially lies on the larger side of the corresponding inequality.

| Perturbation | Boundary | Threshold *d*<sup>\*</sup> | Existence condition | Effect on inequality |
|---|---|---|---|---|
| *R<sub>x</sub>α* | *γ* = *α* | 1 − *γ*/*α* | *γ* < *α* | *γ* < *α* → *γ* > *α* |
| *R<sub>x</sub>γ* | *γ* = *α* | 1 − *α*/*γ* | *α* < *γ* | *γ* > *α* → *γ* < *α* |
| *R<sub>x</sub>β* | *β* = *δ* | 1 − *δ*/*β* | *δ* < *β* | *β* > *δ* → *β* < *δ* |
| *R<sub>x</sub>δ* | *β* = *δ* | 1 − *β*/*δ* | *β* < *δ* | *β* < *δ* → *β* > *δ* |

When treatment passes through Coordination, however, the regime label alone does not determine the outcome. The unstable interior equilibrium

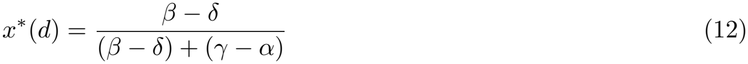

separates the leader and follower basins of attraction. For a *δ*-perturbation, *δ* → (1 − *d*)*δ*, the dose at which this threshold crosses the initial leader fraction *x*_0_ is obtained from *x*^*∗*^(*d*_*b*_) = *x*_0_, giving

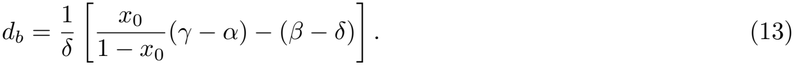

Analogous expressions follow for the other perturbations by substituting the corresponding dose-dependent payoff entry into *x*^*∗*^(*d*). Hence, *d*^*∗*^ marks a change in the underlying game, whereas *d*_*b*_ marks a change in the basin containing the initial condition. These thresholds need not coincide.

Supplementary Fig. S4 resolves these responses as functions of dose by plotting *x*(*T*) and *R*_*N*_ (*T*) separately. Dotted vertical lines mark the regime-transition doses *d*^*∗*^. When a trajectory passes through Coordination, the relevant basin-transition dose *d*_*b*_ is distinguished from *d*^*∗*^ because the qualitative compositional response can change before or after the payoff inequality itself is reversed. This distinction explains why the onset of a response reversal does not, in general, coincide with the regime boundary.

The dependence of *R*_*N*_ (*T*) on treatment horizon follows directly from the shared carrying capacity. At *T* = 15 days, the untreated populations remain between 0.8% and 17% of capacity across the four regimes (Fig. 2), so differences between *N*_no treatment_(*T*) and *N*_treatment_(*T*) remain readily observable. At longer times, both populations approach *K* and their difference in population burden decreases. Thus, the decline of *R*_*N*_ (*T*) at long horizons does not imply that the payoff perturbation has ceased to act. Rather, treatment delays progression toward a common asymptotic population size, and this delay becomes increasingly masked as the remaining growth capacity is exhausted. In contrast, the compositional consequence of treatment can persist because the leader fraction freezes as the density-dependent evolutionary clock slows.

#### Evolutionary-time interpretation of the treatment objective

The evolutionary-time formulation provides a complementary interpretation of the horizon dependence above. Because treatment alters population growth, the treatment and no-treatment populations generally accumulate different amounts of evolutionary time by the same physical horizon *T*. Using Eq. (6), we denote these realized evolutionary times by *τ*_treatment_(*T*) and *τ*_no treatment_(*T*), respectively. The objective in Eq. (11) can therefore be expressed as

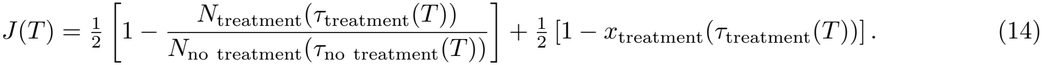

Treatment therefore affects the objective in two coupled ways: it changes the evolutionary trajectory through the perturbed payoff structure and changes how far along that trajectory the population can evolve by time *T*.

At long horizons, if both populations retain positive growth and approach the same carrying capacity *K*, then *R*_*N*_ (*T*) → 0. The compositional effect can nevertheless persist because the treatment population freezes at the leader fraction reached after its finite evolutionary budget has been accumulated. Consequently,

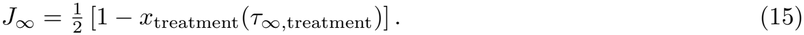

Thus, under a shared carrying capacity, the population-reduction contribution to the objective is transient, whereas treatment-induced changes in the frozen leader fraction can persist after saturation.

### Combination treatment resolves trade-offs between tumor reduction and leader suppression

The opposing effects of single-agent perturbations suggest that jointly targeting complementary payoff terms may better align tumor reduction and leader suppression. We therefore evaluated all six pairwise combinations of the four perturbation classes over a two-dimensional dose grid. The five combinations other than the optimal hypothetical treatment combination *R*_*x*_*β*+*R*_*x*_*δ* are shown for each game regime at *T* = 15 days in Supplementary Fig. S5, with treatment performance evaluated using the dual-treatment objective *J* (*T*).

Among these combinations, *R*_*x*_*β* + *R*_*x*_*δ* provides a particularly consistent way to achieve both treatment goals across game regimes (Fig. 4A–D). At *T* = 15 days, all four regimes contain a joint-dose region with both high tumor reduction and strong leader suppression. The two perturbations have complementary roles: reducing *β* weakens follower support of leaders, while reducing *δ* suppresses growth of the remaining follower population. Importantly, sufficiently strong suppression of *β* also prevents the *R*_*x*_*δ*-induced regime reversal that can restore leader persistence when *R*_*x*_*δ* is used alone. Thus, the combination can suppress follower growth while maintaining ecological conditions unfavorable to leaders.

**Figure 4:**
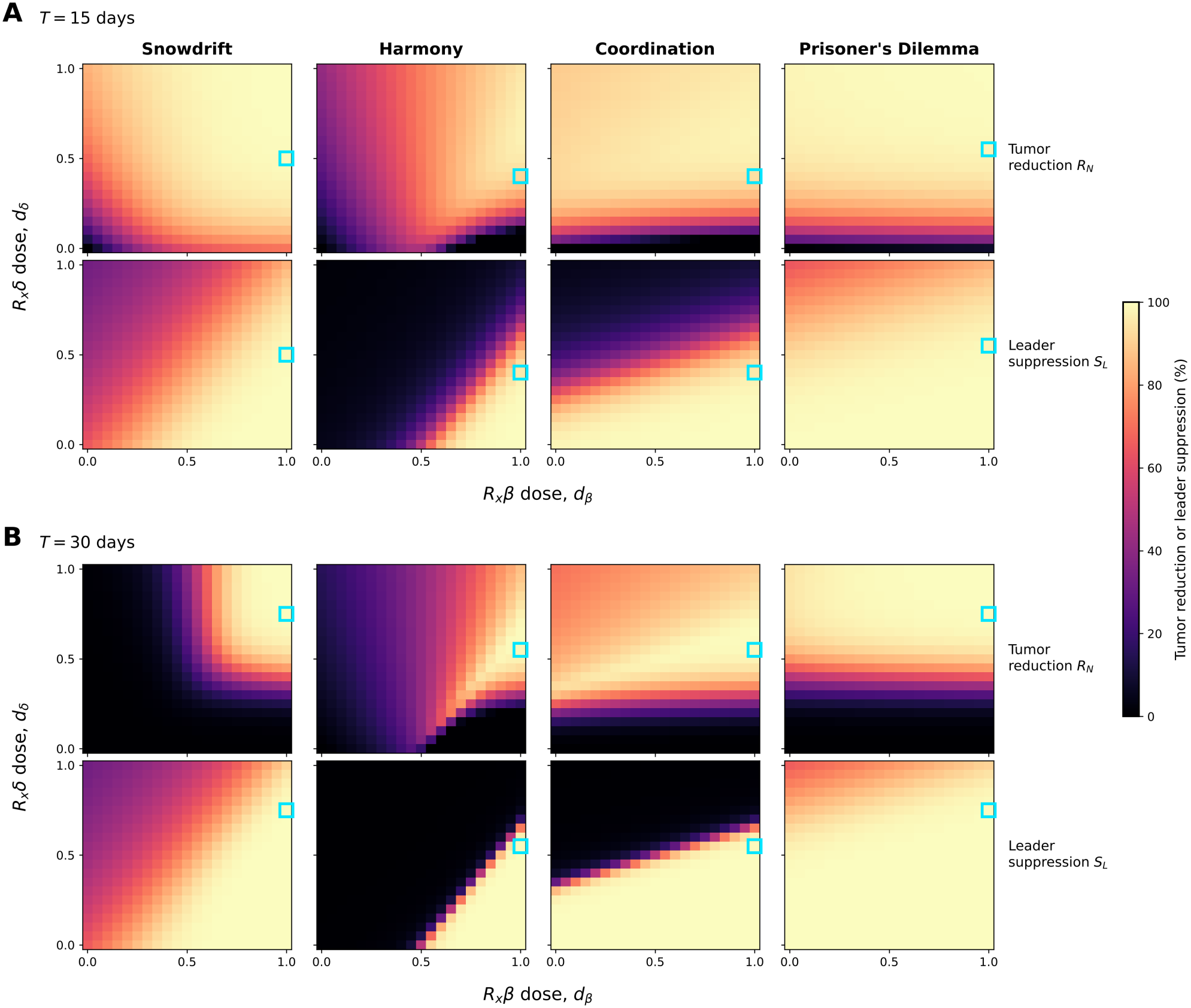
The combined *R*_*x*_*β* + *R*_*x*_*δ* intervention jointly achieves high tumor reduction and leader suppression across all four evolutionary game regimes at an intermediate treatment horizon. Two-dimensional dose landscapes for simultaneous perturbation of *β* (follower support to leaders; dose *d*_*β*_ on the horizontal axis) and *δ* (follower intrinsic growth; dose *d*_*δ*_ on the vertical axis) in the four regimes (columns: Snowdrift, Harmony, Coordination and Prisoner’s Dilemma; untreated baseline *α* = 0.4, *δ* = 0.6; *x*(0) = 0.5, *N* (0) = 10^5^, *K* = 10^10^). For each regime, the upper map shows tumor reduction *R*_*N*_ (*T*) and the lower map leader suppression *S*_*L*_(*T*) = 1*−x*(*T*), both in percent on the common color scale. The open cyan square marks the dose pair maximizing the joint objective *J* (*T*). **A**, *T* = 15 days. In every regime, appropriate combinations of *R*_*x*_*β* and *R*_*x*_*δ* generate regions in which tumor reduction and leader suppression are both high, showing that the two objectives can be achieved together despite their regime-dependent trade-offs under single-agent perturbation. **B**, *T* = 30 days. At the longer horizon, the high dual-objective region shrinks because treated and untreated populations approach the shared carrying capacity *K*, compressing *R*_*N*_ (*T*) even under continuous treatment; the reduced apparent benefit reflects the time-horizon dependence of the tumor-reduction metric rather than loss of the ecological effect of the intervention.

The advantage of combination treatment is most pronounced in Snowdrift and Harmony, where the single-agent analysis showed a strong conflict between the two objectives. In Coordination and Prisoner’s Dilemma, intermediate *R*_*x*_*δ* alone already performs well, and the additional benefit of combination treatment is therefore smaller. Combination treatment is consequently most useful when the underlying game creates a strong trade-off between tumor control and leader suppression.

At *T* = 30 days, the same *R*_*x*_*β* + *R*_*x*_*δ* landscapes show substantially less simultaneous improvement in both objectives (Fig. 4E–H). As established above, this reduction is primarily caused by compression of *R*_*N*_ (*T*) as treated and untreated populations approaching the shared carrying capacity, rather than by disappearance of the treatment-induced ecological effect, the same as we observe in the single-treatment case. The other five pairwise combinations show the same horizon-dependent compression (Supplementary Fig. S6). Together, these results identify *R*_*x*_*β* + *R*_*x*_*δ* as a broadly effective combination for jointly controlling tumor burden and leader composition before population saturation, while emphasizing that the measured tumor-reduction benefit depends on the evaluation horizon.

### NSCLC leader and follower populations play a follower-dominant game

We next asked where the experimentally measured NSCLC leader–follower system lies within the four-game map. Monoculture growth assays were used to estimate the intrinsic growth rates of leaders (*α*) and followers (*δ*), respectively. Co-culture assays at three initial leader:follower ratios (1:1, 1:2 and 1:5) were then fitted jointly to estimate the cross-type interaction parameters (*β* and *γ*). Together, these four parameters define the evolutionary game played by the two phenotypes.

Because the calibration assays cover only the early growth phase (*N/K <* 10^*−*3^), the growth rates were estimated with the exponential limit of the model (Methods). A mild deceleration in the leader monocultures during the final days of the assay is consistent with the cultures approaching confluence in 6-well plates; because this in vitro ceiling reflects the culture vessel rather than tumor tissue, it is not used to estimate the carrying capacity for the simulations.

The fitted parameters place the H1299 leader–follower system in the Prisoner’s Dilemma regime both without and with TGF-*β*1 when the first day is included (Table 3): the payoff inequalities satisfy *β < δ* and *γ > α*, so the follower-dominant state (*x* = 0) is the stable evolutionary outcome. The interior point *x*^*∗*^ lies outside [0, 1] (*x*^*∗*^ = −5.4 without and −1.0 with TGF-*β*1), so there is no interior equilibrium and the leader fraction declines from any initial composition. Biologically, followers hold an intrinsic growth advantage (*α < δ*), evident in the monoculture growth curves of Fig. 5A,B, while the co-culture fits give *γ > β* (Fig. 5C–F), indicating that leaders subsidize follower expansion more than followers reciprocate. Because *δ > α*, the strict payoff ordering *γ > δ > α > β* corresponds to the Deadlock game [13, 14], which belongs to the Prisoner’s Dilemma class under the sign-based convention of Table 1.

**Table 3:** Best-supported parameter estimates for the H1299 leader–follower system, with and without the first day after plating. Including the first day (main fit): days 0–4, every series normalized to its day-0 value. Excluding the first day: days 1–4. *α* and *δ* are bootstrap means from the monoculture fits (replicate bootstrap); a single *δ*, is used in both conditions. *β* and *γ* come from the joint fit of all six co-cultures under the case with the lowest AICc: *H*_0_ (*β* and *γ* shared by both conditions) when the first day is included, and *H*_*γ*_ (only *γ* differs between conditions) when it is excluded. Values in brackets are 95% bootstrap confidence intervals; an entry spanning both conditions is a shared parameter. With the first day excluded, *x*^*∗*^ is the unstable threshold of a Coordination game; every observed initial leader fraction lies below it (*x*_0_ *≤* 0.45 at day 1, below the lower 95% bound of *x*^*∗*^, 0.63), so the population again converges to *x* = 0. The predicted outcome, followers taking over the population, is therefore the same for both fits and both conditions; only the game label changes. In both fits, 100% of the bootstrap fits fall in the same game class. The remaining cases are given in Supplementary Table S2.

|  | **(days 0–4)** |  | **(days 1–4)** |  |
| **Parameter (day<sup>−1</sup>)** | TGF-*β*1- | TGF-*β*1+ | TGF-*β*1- | TGF-*β*1+ |
|---|---|---|---|---|
| *α* | 0.3796 [0.3321, 0.4187] | 0.1212 [0.0478, 0.1653] | 0.3656 [0.3030, 0.4119] | 0.0811 [0.0278, 0.1194] |
| *δ* | 0.4475 [0.4157, 0.4683] |  | 0.5727 [0.4998, 0.6227] |  |
| Case | *H*<sub>0</sub>: *β*, *γ* shared |  | *H*<sub>*γ*</sub>: *β* shared, *γ* differs |  |
| *β* | 0.123 [0.087, 0.155] |  | −0.146 [−0.191, −0.105] |  |
| *γ* | 0.764 [0.688, 0.827] |  | 0.008 [−0.063, 0.072] | −0.240 [−0.323, −0.156] |

**Figure 5:**
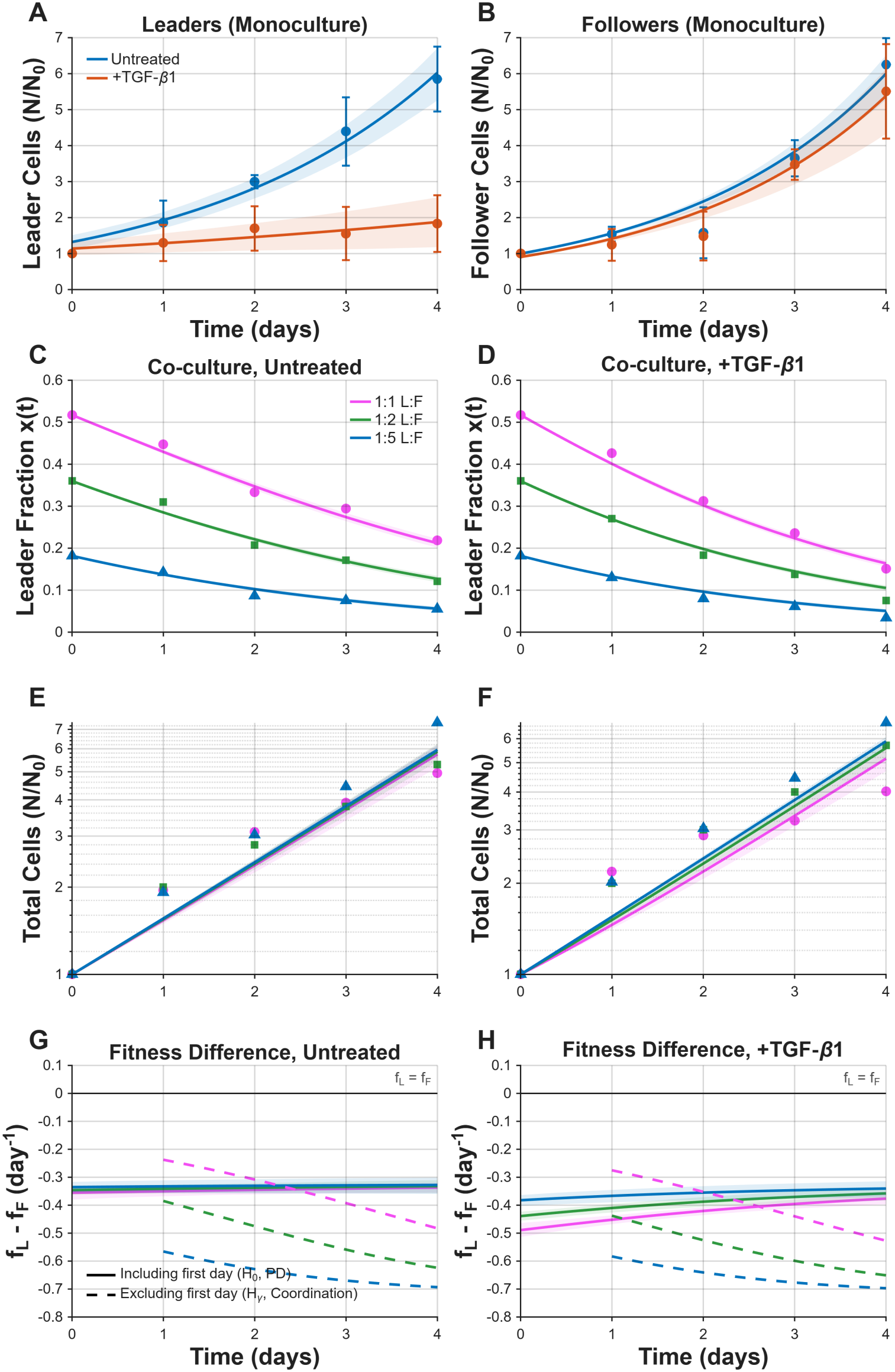
Calibration of the leader–follower game model to monoculture and co-culture growth data. **A–B** Monoculture growth of isolated leader (A) and follower (B) populations in untreated (blue) and TGF-*β*1-treated (orange) conditions, normalized to day 0. Points show the mean *±* SD of five replicates; lines show exponential fits, and shaded bands their 95% replicate-bootstrap confidence intervals. These fits give the payoff entries *α* and *δ*: TGF-*β*1 suppresses leader growth but has little effect on follower growth. **C–D** Leader fraction *x*(*t*) in co-cultures seeded at 1:1 (magenta), 1:2 (green) and 1:5 (blue) leader:follower, without (C) and with (D) TGF-*β*1. **E–F** Total cell population *N/N*_0_, on a logarithmic *y*-axis, for the same co-cultures without (E) and with (F) TGF-*β*1. In C–F, points show the measurements (one replicate per ratio), and lines show a single joint fit of the model to all six co-cultures, with *α* and *δ* fixed from A–B and the interaction parameters *β* and *γ* shared by both conditions (case *H*_0_). Shaded bands show 95% residual-bootstrap confidence intervals. The model underestimates the total co-culture population on days 1–2 (see text). **G–H** Fitness difference between leaders and followers, *f*_*L*_ *− f*_*F*_, along each fitted co-culture trajectory without (G) and with (H) TGF-*β*1, in the same colors as C–F. Solid lines and bands: fit including the first day (case *H*_0_, Prisoner’s Dilemma), as in C–F. Dashed lines: fit excluding the first day (best case *H*_*γ*_, Coordination; Table 3), shown from day 1. The leader fraction decreases whenever *f*_*L*_ *− f*_*F*_ *<* 0; the difference is negative for every co-culture under both fits, so leaders lose in all co-cultures whichever game describes the system. In the Coordination fit, *f*_*L*_ *− f*_*F*_ *>* 0 only above the threshold *x*^*∗*^, which no co-culture reaches. Fits of the other three cases, the comparison between cases, and leave-one-ratio-out prediction are shown in Supplementary Figs. S7, S8 and S9.

To determine whether TGF-*β*1 also alters the interactions, the co-culture data at all three seeding ratios (1:1, 1:2 and 1:5) were fitted jointly under four cases, with *α* and *δ* fixed from the monoculture fits: (i) *β* and *γ* are the same in both conditions (*H*_0_); (ii) only *β* differs between conditions (*H*_*β*_); (iii) only *γ* differs (*H*_*γ*_); and (iv) both differ (*H*_*βγ*_). In the shared case, *β* = 0.123 (95% CI [0.087, 0.155]) and *γ* = 0.764 ([0.688, 0.827]). When the interactions are allowed to depend on TGF-*β*1, the estimates change very little: *β* shifts from 0.130 to 0.114 (*H*_*β*_ and *H*_*βγ*_), and *γ* from 0.757 to 0.773–0.774 (*H*_*γ*_ and *H*_*βγ*_), with confidence intervals that largely overlap between the two conditions (Supplementary Table S2). The four fitted curves are nearly indistinguishable (Supplementary Fig. S7). In all four cases, the follower-to-leader payoff is weak but clearly positive (*β* ≤ 0.17), whereas the leader-to-follower payoff is strong (*γ* ≥ 0.64 across all intervals). The *β* and *γ* intervals never overlap, and *β < δ* and *γ > α* hold across the entire intervals in both conditions. The Prisoner’s Dilemma classification is therefore independent of which case is assumed. In every case *x*^*∗*^ lies outside [0, 1] (Supplementary Table S2). Profile likelihoods confirm that all fitted parameters are practically identifiable: *α* and *δ* in both conditions and the shared *β* and *γ* each have a well-defined maximum and a bounded 95% confidence interval (*β*: [0.069, 0.175]; *γ*: [0.693, 0.837] day^*−*1^), and the joint (*β, γ*) confidence region is nearly circular, indicating that the two interaction parameters are not correlated (Supplementary Fig. S11). Which case is best supported by the data is examined in the next section.

### Regime robustness under microenvironmental perturbation

TGF-*β*1 changed leader growth but did not change the game regime. Its only detectable effect was a marked reduction in the leader intrinsic growth rate (*α*), while follower growth (*δ*) remained nearly unchanged. Among the four co-culture fitting cases, the case with *β* and *γ* shared by both conditions (*H*_0_) was best supported by the data: allowing *β, γ* or both to change with TGF-*β*1 reduced the fitting error by less than 0.3%, which did not justify the additional parameters (ΔAICc = 2.3 for *H*_*β*_ and *H*_*γ*_, and 4.8 for *H*_*βγ*_). Consistently, when both interactions were allowed to change, the bootstrap confidence intervals for the TGF-*β*1-induced changes included zero (Δ*β*: [−0.083, 0.050]; Δ*γ*: [−0.131, 0.156] day^*−*1^); profile likelihoods of Δ*β* and Δ*γ* under *H*_*β*_, *H*_*γ*_ and *H*_*βγ*_ likewise include zero (Supplementary Fig. S11H–K). Supplementary Fig. S8 summarizes this comparison: panel A shows that every case with a TGF-*β*1-dependent interaction scores worse than the shared case, and panels B and C show that the bootstrap distributions of the changes in *β* and *γ* are centered close to zero. Thus, TGF-*β*1 acts by slowing leader growth, while the leader–follower interactions and the Prisoner’s Dilemma structure, with follower dominance and long-term leader loss, are preserved (Table 3).

This change in *α* is reflected in the time-course fits shown in Figs. 5C-F. Across all three seeding ratios, the model captures the decline in leader fraction and the overall increase in cell population size with and without TGF-*β*1. The model underestimates the total population on days 1–2 in all co-cultures, which grow almost twofold during the first day, faster than either cell type grows in monoculture; this early burst is not described by constant per-capita rates and may reflect recovery after plating. When the first day after plating is excluded (days 1–4, every series normalized to its day-1 value, all four parameters re-estimated), the interactions become weak or inhibitory and the system is classified as Coordination in both conditions (Table 3). The best case allows *γ* to change with TGF-*β*1 (*H*_*γ*_; ΔAICc of *H*_0_ = 3.8): *β* = −0.15, and *γ* = 0.01 without and −0.24 day^*−*1^ with TGF-*β*1. The Coordination threshold is *x*^*∗*^ = 0.67 [0.63, 0.71] without and 0.69 [0.65, 0.75] with TGF-*β*1, and lies between 0.61 and 0.80 across all four cases (Supplementary Table S2). Every observed initial leader fraction lies below this threshold (*x*_0_ ≤ 0.45 at day 1; *x*_0_ ≤ 0.52 at day 0), so in Coordination the co-cultures also start in the follower basin and converge to the follower-only state. Coordination has two stable states, *x* = 0 and *x* = 1; the data select *x* = 0 because the populations start below *x*^*∗*^. Fig. 5G–H shows this directly: along every fitted trajectory, the fitness difference *f*_*L*_ − *f*_*F*_ = (*β* − *δ*) + (*α* − *β* − *γ* + *δ*)*x* is negative under both fits, so leaders lose in all co-cultures. The predicted outcome is therefore the same in both fits, whereas the classification as Prisoner’s Dilemma rather than Coordination depends on how the post-plating phase is treated; a leader-majority co-culture seeded above *x*^*∗*^ would distinguish the two. Under TGF-*β*1, the leader fraction declines more rapidly, whereas cell population growth remains similar, consistent with a faster leader loss under TGF-*β*1.

We next tested whether the calibrated model could predict data it was not fitted to. Because each seeding ratio has a single replicate, all three ratios were used for parameter estimation, and predictive ability was assessed by leave-one-ratio-out cross-validation: the model was fitted to two ratios and used to predict the third. The predicted leader fraction and tumor growth trajectories agree well with the held-out 1:2 and 1:5 co-cultures in both conditions, with prediction errors close to those obtained when these data are included in the fit (Supplementary Fig. S9). In that figure, each column corresponds to one held-out ratio: solid lines show the prediction made without that ratio, shaded bands its 95% prediction interval, and dotted lines the fit that includes all ratios. For the held-out 1:2 and 1:5 co-cultures, the predictions stay close to the full fit. Holding out the 1:1 ratio gave the largest loss in accuracy, because *γ* is informed mainly by the most leader-rich culture. Each fold preserved the Prisoner’s Dilemma classification, with (*β, γ*) = (0.128, 0.897), (0.135, 0.756) and (0.102, 0.714) day^*−*1^ when the 1:1, 1:2 and 1:5 ratios, respectively, were held out.

Finally, sensitivity analysis showed that the Prisoner’s Dilemma classification is robust to moderate parameter variation. In both untreated and TGF-*β*1 conditions, ±10% perturbations of the fitted parameters did not shift the system into a different game regime, and all Monte Carlo samples with joint ±25% variation remained in the same regime; the nearest boundary (*γ* = *α*, untreated) requires a symmetric perturbation of 33.6% (Supplementary Figure S10). The most influential parameters for leader fraction and cell population were *γ* and *δ*. Together, these results show that the H1299 leader–follower system is robustly follower-dominant and, in the fit including the first day, occupies the Prisoner’s Dilemma regime.

#### Treatment predictions for the calibrated H1299 system

Finally, we applied the treatment framework to both H1299 calibrations. Consistent with the calibration, these simulations use exponential growth (no carrying capacity). Each starts from the measured 1:1 co-culture on the first day of its fit (fit including the first day: *x*_0_ = 0.52, *N*_0_ = 8.7 × 10^5^; fit excluding the first day: *x*_0_ = 0.45 untreated and 0.43 with TGF-*β*1, *N*_0_ = 1.7–1.9 × 10^6^), and treatment lasts *T* = 15 days (Supplementary Table S3). Because both fitted systems are follower-dominant, untreated leaders decline to *x*(*T*) *<* 0.01, so treatments differ mainly in tumor reduction and in their effect on the absolute number of leaders, *L*(*T*) = *x*(*T*)*N* (*T*). Under both fits, follower-growth suppression (*R*_*x*_*δ*) is the best single intervention, at an intermediate dose (*d* = 0.52 and 0.58 including the first day, 0.48 and 0.51 excluding it, without and with TGF-*β*1), and reduces the total population by 88–99%. However, by slowing selection against leaders, it increases the absolute leader number without TGF-*β*1, by 45% in the fit including the first day and by 114% in the fit excluding it. A leader-targeting partner prevents this, but which partner is best depends on the inferred interactions. In the fit including the first day, followers support leaders (*β >* 0), and the best pair is *R*_*x*_*β* + *R*_*x*_*δ*: it fully suppresses *β* with an intermediate *δ* dose (*d*_*δ*_ = 0.60–0.66), reducing the total population by 95–97% and the absolute leader number by 73–79%. In the fit excluding the first day, followers inhibit leaders (*β <* 0), so reducing *β* would help leaders; the optimal *R*_*x*_*β* dose is zero, and the best pair is instead *R*_*x*_*α* + *R*_*x*_*δ*, which reduces the absolute leader number by 34% without TGF-*β*1 rather than increasing it. With TGF-*β*1, leaders are already strongly suppressed in this fit, and no pair optimized under the objective *J* reduces their absolute number (*R*_*L*_ = −6% for the best pair, compared with −34% for *R*_*x*_*δ* alone). In this fit, *J* is close to its maximum for every option (0.987–0.993), so the absolute leader reduction *R*_*L*_, rather than *J*, distinguishes the treatments. The robust prediction is therefore that *R*_*x*_*δ* should be combined with a leader-targeting agent; whether that agent should reduce follower support to leaders or leader intrinsic growth depends on the sign of *β*, which the current data do not determine.

### Treatment robustness across game space

The preceding analysis used representative payoff values for each regime. To test whether the preferred interventions depend on these particular choices, and to locate both H1299 calibrations on the same kind of map, we fixed the leader-to-follower payoff *γ* and the follower intrinsic growth rate *δ* at their H1299 estimates and swept the follower-to-leader payoff *β* ∈ [−0.5, 1.4] and the leader intrinsic growth rate *α* ∈ [0, 1.5] day^*−*1^, once for each calibration (Fig. 6A–B: fit including the first day, *γ* = 0.764, *δ* = 0.4475 day^*−*1^; Fig. 6C–D: fit excluding the first day, *γ* = 0.008, *δ* = 0.573 day^*−*1^). The regime boundaries are then *β* = *δ* (vertical) and *α* = *γ* (horizontal). In the first plane all four games appear, and because TGF-*β*1 changes only *α* in this fit, it moves the system straight down, deeper into the Prisoner’s Dilemma quadrant (Fig. 6A-B). In the second plane, *γ* is close to zero, so almost the whole plane is Coordination (*β < δ*) or Harmony (*β > δ*), and the H1299 system stays in the Coordination quadrant. At each point, we optimized treatment strength separately for every single intervention and every pairwise combination and recorded the treatment maximizing *J* (*T*) at *T* = 15 days, so that tumor reduction and leader suppression contribute on the same scale.

**Figure 6:**
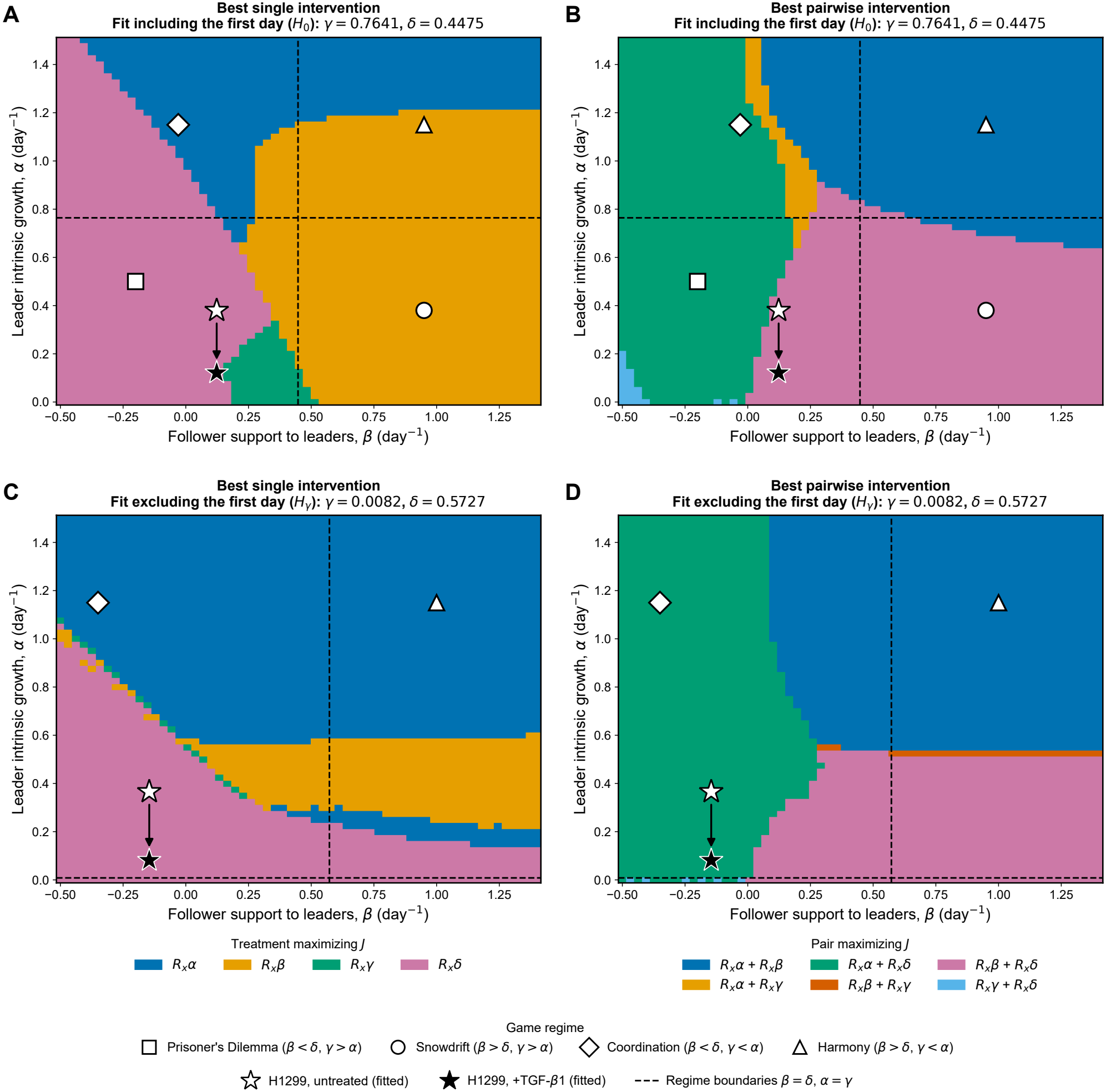
Optimal treatment strategy across evolutionary game space and the position of the H1299 system for both sets of calibrated values. The follower-to-leader payoff *β* (horizontal axis) and the leader intrinsic growth rate *α* (vertical axis) were varied with the other two parameters fixed at their H1299 estimates (Table 3): **(A, B)** fit to days 0–4 (*γ* = 0.7641, *δ* = 0.4475 day^*−*1^); **(C, D)** fit to days 1–4 (*γ* = 0.0082, *δ* = 0.5727 day^*−*1^, untreated estimates). The dashed lines are the regime boundaries *β* = *δ* and *α* = *γ*, and the open symbols mark the four quadrants: square, Prisoner’s Dilemma; circle, Snowdrift; diamond, Coordination; triangle, Harmony. In C and D, *γ* is close to zero, so the Prisoner’s Dilemma and Snowdrift quadrants are reduced to a thin strip at *α <* 0.01 day^*−*1^. Stars mark the calibrated H1299 system without (open) and with (filled) TGF-*β*1, and the arrow shows the decrease in *α* caused by TGF-*β*1. In the fit to days 0–4, TGF-*β*1 changes only *α*, moving the system deeper into the Prisoner’s Dilemma quadrant. In the fit to days 1–4, the system stays in the Coordination quadrant; TGF-*β*1 also lowers *γ* (to *−*0.24), so the filled star in C and D is drawn at its (*β, α*) position, and evaluated at its full parameter set it has the same best single and pairwise interventions as shown. At each point, treatment strength was optimized at *T* = 15 days (*x*(0) = 0.5, *N* (0) = 10^5^, *K* = 10^10^) to maximize *J* (*T*). **(A, C)** Best single intervention among *R*_*x*_*α, R*_*x*_*β, R*_*x*_*γ* and *R*_*x*_*δ*: the preferred agent changes near the regime boundaries and also within regimes, so the choice of a single agent depends on the game and on the composition it selects. All four H1299 points lie in the *R*_*x*_*δ* region. **(B, D)** Best pairwise intervention among the six two-parameter combinations. Around the H1299 points, the best pairs contain *R*_*x*_*δ*: *R*_*x*_*β* + *R*_*x*_*δ* for the fit to days 0–4, where followers support leaders (*β >* 0), and *R*_*x*_*α* + *R*_*x*_*δ* for the fit to days 1–4, where followers inhibit leaders (*β <* 0), in both conditions.

Treatment preference is organized into extended regions of game space rather than being specific to the representative payoff sets. Among single agents (Fig. 6A), *R*_*x*_*β* is preferred over the largest share of the plane (45%), covering Snowdrift, the lower part of Harmony and a band of the Prisoner’s Dilemma and Coordination quadrants next to *β* = *δ*, where suppressing follower support to leaders lowers leader fitness while retaining follower competition. *R*_*x*_*δ* (30%) dominates the rest of the Prisoner’s Dilemma quadrant and the adjacent part of Coordination, where followers already hold the selective advantage and reducing their growth yields substantial population reduction while leader suppression is largely preserved. *R*_*x*_*α* (23%) is preferred where leaders are favored, in the upper part of Harmony (*α* above about 1.2 day^*−*1^) and in much of Coordination, and *R*_*x*_*γ* only in a small pocket (3%) at low *α* next to *β* = *δ*. The single-agent winner is thus organized by, but not uniquely determined by, the game regime: the preference changes near the regime boundaries but also within regimes, as the composition that the game selects shifts across the plane. In the plane of the fit including the first day, both H1299 points lie in the *R*_*x*_*δ* region, with optimal doses *d* = 0.52 (untreated) and 0.58 (TGF-*β*1), consistent with the doses obtained for the calibrated co-culture initial condition (see Treatment predictions for the calibrated H1299 system). In the plane of the fit excluding the first day (Fig. 6C), *R*_*x*_*α* becomes the most common single agent (59% of the plane), because with *γ* ≈ 0 leaders gain little from followers and their fitness is set mainly by *α. R*_*x*_*δ* (26%) is again preferred at low *α*, and both H1299 points lie in this region.

The distinction between perturbations acting on the two fitness terms of the same phenotype can be understood from their composition-dependent contributions. Follower fitness is

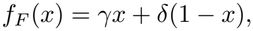

so that

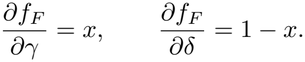

As the system approaches follower dominance (*x* → 0), the contribution of the leader-dependent term *γ* vanishes, whereas the follower self-interaction term *δ* determines the fitness of the remaining population. Perturbing *δ* therefore acts directly on the growth of the dominant phenotype, while perturbing *γ* primarily alters the selective advantage of followers when leaders remain present.

The corresponding argument holds near leader dominance. Since

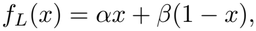

we have

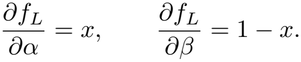

Thus, as *x* → 1, leader fitness becomes increasingly controlled by *α*, whereas the contribution of follower-dependent support *β* vanishes. Perturbing *α* therefore directly suppresses the growth of a leader-dominated population, while perturbing *β* is most consequential while followers remain sufficiently abundant to influence leader fitness.

These two mechanisms distinguish direct suppression of the phenotype selected by the game from perturbations that alter the underlying direction of selection. Self-type terms (*α* for leaders and *δ* for followers) become dominant as the corresponding phenotype approaches fixation, whereas cross-type terms (*β* and *γ*) are most influential in mixed populations and near ecological transitions where changing cross-type support can redirect the evolutionary outcome. Finally, the treatment simulations extend beyond the four-day calibration window. The H1299 predictions use exponential growth, as in the calibration, so they do not depend on an assumed carrying capacity or initial population size (Supplementary Table S3).

Combination-treatment preferences are more uniform across the game space (Fig. 6B). In the plane of the fit including the first day, pairs that include *R*_*x*_*δ* are optimal over 64% of the plane: *R*_*x*_*β* + *R*_*x*_*δ* (34%) across Snowdrift, the Prisoner’s Dilemma quadrant near *β* = *δ* and the lower part of Harmony, and *R*_*x*_*α* + *R*_*x*_*δ* (30%) where followers give little or negative support to leaders (*β* below about 0.15 day^*−*1^), in the Prisoner’s Dilemma and Coordination quadrants. When leaders grow fast, *R*_*x*_*α* + *R*_*x*_*β* (33%) is preferred. The remaining pairs appear only in narrow strips between these regions. This is the continuous-space counterpart of the single-regime result: no single agent is universally best, but a follower-growth-reducing component (*R*_*x*_*δ*) paired with a component that prevents leader re-enrichment is broadly robust. Robustness is therefore regime-dependent for single agents and largely regime-independent for *δ*-containing combinations. For the H1299 system, the best pair depends on the calibration. In the fit including the first day, both points lie in the *R*_*x*_*β* + *R*_*x*_*δ* region (*J* = 0.957 untreated and 0.969 with TGF-*β*1, compared with 0.946 and 0.943 for *R*_*x*_*α* + *R*_*x*_*δ*; Fig. 6B), and TGF-*β*1 moves the system deeper into it. In the fit excluding the first day, *β <* 0 and both points lie in the *R*_*x*_*α* + *R*_*x*_*δ* region (Fig. 6D), which covers 33% of that plane, most of the Coordination quadrant at low *β*. The *δ*-containing component is common to both, and the partner follows the sign of *β*, as the organization of the map predicts.

This organization follows from the ecological role of each payoff. Where followers dominate and support leaders (*β >* 0), *δ* controls follower growth while *β* controls the fitness leaders obtain from the abundant follower population, so *R*_*x*_*β* +*R*_*x*_*δ* suppresses follower-driven growth while limiting leader re-enrichment. Where followers give little or negative support (*β* near or below zero), reducing *β* has little effect, or even weakens an inhibition of leaders, so the partner of *R*_*x*_*δ* shifts to *R*_*x*_*α*, which lowers leader fitness directly. When leaders grow fast, both terms of leader fitness must be reduced, and *R*_*x*_*α* + *R*_*x*_*β* becomes optimal. Near coexistence and stability boundaries, cross-interaction terms become more influential because both phenotypes remain abundant, allowing other combinations to become competitive.

## Discussion

We developed a minimal evolutionary game theory framework for leader–follower tumor dynamics, used it to connect measurable growth interactions to canonical ecological game regimes, and studied long-term ecological outcomes and treatment trade-offs. In this model, leader and follower cells are represented as two interacting phenotypes whose fitness depends on both intrinsic growth and cross-type effects. This formulation maps mono- and co-culture growth measurements onto a four-parameter payoff matrix and classifies the resulting dynamics into one of four canonical game regimes: Snowdrift, Harmony, Coordination, or Prisoner’s Dilemma. Across these regimes, the model predicts distinct long-term ecological outcomes and distinct treatment trade-offs between reducing total tumor burden and suppressing leader-cell enrichment. In contrast to previous evolutionary-game studies of non-small cell lung cancer, in which the game was inferred from competition between drug-sensitive and resistant cells [9], here the payoff structure is inferred for two cooperating phenotypes of collective invasion and linked directly to treatment trade-offs between tumor burden and composition.

This regime-centered interpretation also clarifies treatment design. Across the full game map, the best intervention depends on whether tumor reduction and leader suppression are aligned or opposed by the underlying ecological structure. In Snowdrift and Harmony, single treatments often improve one objective at the expense of the other, making combination therapy necessary. In contrast, in Coordination and especially in Prisoner’s Dilemma, follower-targeted therapy performs well because reducing the proliferative follower population is compatible with the long-term decline of leaders.

These treatment results should be interpreted as ecological hypotheses rather than drug-specific predictions. The perturbation classes *R*_*x*_*α, R*_*x*_*β, R*_*x*_*γ*, and *R*_*x*_*δ* represent idealized changes to single payoff entries. Real therapies are unlikely to act on only one payoff entry. For example, standard cytotoxic agents may reduce the net growth or survival of both phenotypes, corresponding to simultaneous effects on *α* and *δ*. Targeted inhibitors of growth or cell-cycle pathways may also affect both phenotypes, with the degree of selectivity depending on phenotype-specific pathway dependence. Similarly, interventions that alter YAP/TAZ signaling, TGF-*β* signaling, extracellular matrix remodeling, paracrine communication, or collective-invasion programs may shift both intrinsic fitness terms and cross-type interaction terms [16, 17, 18, 19, 15]. Thus, the value of the model is not that it assigns each drug to a single parameter, but that it provides a quantitative language for asking how a therapy reshapes the ecological game played by leader and follower cells.

A key insight is that game regime identity provides a more stable organizing principle than any single fitted parameter. Although changes in individual parameters can alter transient dynamics, the qualitative long-term behavior is determined by the relative inequalities among payoff entries. In the calibrated H1299 NSCLC leader–follower system, followers take over the population both with and without TGF-*β*1. When the first day after plating is included, the fitted system is a Prisoner’s Dilemma with no interior equilibrium; when it is excluded, it is a Coordination game whose threshold (*x*^*∗*^ ≈ 0.67–0.69) lies above every observed leader fraction (Table 3). In both descriptions, leaders decline in frequency over time while followers drive long-term population expansion, so the predicted outcome does not depend on the fit even though the game label does. The interaction parameters were practically identifiable, the calibrated model predicted co-cultures seeded at ratios it was not fitted to, and, within each fit, the classification was robust to the full parameter uncertainty estimated from the data.

Biologically, the fitted parameter structure suggests that the H1299 leader–follower system is not simply a case in which followers grow faster than leaders. Rather, in the fit including the first day, it is an asymmetric ecological interaction in which leaders promote follower fitness while followers ultimately dominate the population in the long term. This picture is consistent with the idea that leaders may act less as self-sustaining clones and more as specialized facilitators of collective invasion. TGF-*β*1 acted mainly by suppressing leader growth, with little effect on follower growth; in the fit including the first day, no change in the leader–follower interactions was detectable. It therefore strengthens selection against leaders in both fits: it moves the system in the Prisoner’s Dilemma quadrant (Fig. 6A-B), and in the Coordination description it raises the threshold that the leader fraction would have to exceed for leaders to win (Supplementary Table S2). The fitted payoffs also raise a question that game classification alone does not answer: if followers consistently outcompete leaders, why do leaders persist? Followers have a proliferative advantage and, in the fit including the first day, gain more from leaders than leaders gain from followers, so selection for growth works against the leaders that support invasion. In the model, shared growth limitation offers one explanation: as the population approaches its carrying capacity, selection slows and the composition freezes before leaders are lost, so invasion-associated phenotypes can persist despite their growth disadvantage. This is a model prediction rather than an experimental observation, since the calibration assays stay far below carrying capacity. TGF-*β*1, by reducing *α*, changes how fast this selection acts but not its direction. Other mechanisms, including spatial organization and selection on invasion as well as growth, may also maintain leaders and are natural directions for future work.

For the fitted NSCLC system, follower-targeted growth suppression strongly reduces tumor burden because followers dominate population growth. In this regime, reducing follower growth can decrease tumor burden without driving persistent leader enrichment in composition, but it slows selection against leaders and can increase their absolute number. This benefit has a limit: in the fit including the first day, reducing follower growth by more than *d*^*∗*^ = 1 − *β/δ* ≈ 0.72 reverses *β < δ* and moves the system into the Snowdrift regime, where leaders persist. In the fit excluding the first day, *β <* 0, so reducing follower growth cannot reverse *β < δ*. An intermediate rather than maximal follower-targeted dose is therefore expected to balance tumor reduction and leader suppression. Under both calibrations, *R*_*x*_*δ* is the best single intervention, but without TGF-*β*1 it increases the absolute number of leaders, and a leader-targeting partner is needed to prevent this (Supplementary Table S3). Which partner is best depends on the inferred interactions: reducing follower support to leaders (*R*_*x*_*β* + *R*_*x*_*δ*) when followers support leaders, as in the fit including the first day, and reducing leader intrinsic growth (*R*_*x*_*α* + *R*_*x*_*δ*) when followers inhibit leaders, as in the fit excluding it (Fig. 6B and D). More broadly, the combination of reducing follower support to leaders and reducing follower intrinsic growth is a robust strategy across multiple game regimes when followers support leaders. This suggests a general design principle: effective treatment of leader–follower systems may require pairing a tumor-burden-reducing component with a component that targets the leaders, chosen according to how the leaders are sustained. Because the two calibrations disagree on the sign of *β*, an experiment that measures whether followers support or inhibit leader growth, for example, a co-culture seeded with a leader majority, would identify the right partner.

The two-phenotype representation is a deliberate simplification of the more complex heterogeneity present in NSCLC tumors. Indeed, Matsuk et al.[4] identified three metabolically distinct subpopulations within H1299 cells, exhibiting different invasive behaviors and oxygen-dependent spatial organization. While our framework captures the interactions between experimentally isolated leader and follower populations, future extensions could incorporate additional phenotypes and their interactions to investigate how greater cellular heterogeneity influences evolutionary dynamics and treatment responses.

Several limitations should be noted. First, the model assumes a well-mixed population and a linear interaction structure over the time window of the assays, so it does not explicitly represent spatial invasion geometry or evolving microenvironmental heterogeneity. Second, the model does not include phenotype switching, mutation, or resistance evolution. These processes may become important over longer time scales or under sustained treatment. Third, resource limitation is represented through a shared logistic density-dependent factor. While this formulation bounds total population size, it assumes that density dependence affects leader and follower growth equally. More complex forms of resource limitation, including phenotype-specific density dependence or competition, could alter both population growth and compositional dynamics near carrying capacity. Fourth, leader fraction is used as a proxy for invasion potential, not as a direct measurement of invasion or metastasis. This proxy is biologically motivated by the invasive role of leader cells, but it should ultimately be validated against direct invasion metrics such as invasion distance, chain formation, or metastatic burden in vivo. Fifth, the calibration data are limited: each co-culture seeding ratio was measured in a single replicate over four days, so the conclusion that TGF-*β*1 leaves *β* and *γ* unchanged in the fit including the first day means that no change was detectable rather than that the interactions are proven to be identical; when the first day is excluded, the best-supported fit allows *γ* to change with TGF-*β*1. The model also underestimates the rapid increase in total cells during the first day after seeding, a phase that constant per-capita rates do not capture. The game label of the H1299 system also depends on including this first day: when it is excluded, the fitted interactions are weak or inhibitory, and the system is classified as Coordination rather than Prisoner’s Dilemma. The predicted outcome, follower dominance at the observed initial compositions, is the same in both cases (Table 3), but a co-culture seeded with a leader majority, above *x*^*∗*^, would be needed to tell the two games apart. The same uncertainty affects the treatment predictions: both calibrations agree that *R*_*x*_*δ* is the best single agent and that it needs a leader-targeting partner, but they select different partners (Supplementary Table S3). The game-space maps use the general model with *K* = 10^10^; removing the carrying capacity changes the best intervention on less than 5% of each map and at none of the H1299 points.

These limitations point to natural next steps. Future work could couple the present ecological framework to spatial invasion models, explicitly incorporate resistance evolution and adaptive dosing, and calibrate treatment-specific perturbations using longitudinal drug-response data. It will also be important to test whether other leader–follower systems map to different game classes for collectively invading tumors.

In summary, leader–follower tumor dynamics can be interpreted through a compact evolutionary game framework. By fitting monoculture and co-culture assays, the model converts experimentally measurable growth behavior into interpretable game parameters and then into predictions about tumor burden, leader composition, and treatment trade-offs. In this sense, the value of the model is not only that it reproduces observed dynamics but also that it organizes heterogeneous tumor behavior into a small number of ecological regimes with distinct therapeutic implications, providing a foundation for designing and testing therapies that account for both tumor burden and the evolutionary composition of invasive tumor populations.

## Methods

### Leader and follower cell isolation and growth assays

The leader/follower isolation protocol and the general growth-assay procedure were described previously [3]. Briefly, leader and follower cells were isolated from the H1299 NSCLC cell line using SaGA [7]. Leader-only and follower-only cultures, as well as leader–follower co-cultures, were evaluated for proliferative growth using a two-dimensional (2D) cell culture assay in the presence and absence of TGF-*β*1. Cells were plated at approximately 20% confluency in 6-well plates in standard growth medium and allowed to attach overnight. The following day, cultures were washed twice with PBS and switched to defined experimental media (± TGF-*β*1), which were refreshed daily.

Cells were counted daily at five time points (days 0–4). At each time point, both detached and adherent cells were harvested, pooled, and centrifuged, and total viable cell numbers were counted on a DeNovix CellDrop cell counter using trypan blue exclusion. In co-cultures, the percentages of leader and follower cells were determined by flow cytometry, using CD70 to identify leaders and IL13RA2 to identify followers. Leader and follower numbers were then obtained as *L* = *xN* and *F* = (1 − *x*)*N*, where *N* is the total viable cell count and *x* the leader fraction.

Monoculture experiments were performed with five independent biological replicates. The monoculture and 1:1 co-culture data (Fig. 5A–D, 1:1 series) were published in [3]. For the present study, we conducted additional leader–follower co-culture growth assays with initial leader:follower ratios of 1:2 and 1:5, each in the presence and absence of TGF-*β*1, following the same protocol; each co-culture seeding ratio was measured in a single replicate.

### Model calibration

The calibration assays span only the early growth phase, with the population reaching at most 8 × 10^6^ cells over four days, corresponding to *N/K <* 10^*−*3^ for *K* = 10^10^. Under these conditions, the logistic density factor (1 − *N/K*) differs from unity by less than 0.1% throughout the calibration period. We therefore use the exponential approximation for parameter calibration and the H1299-specific treatment analyses, while retaining the full logistic formulation for the general game-regime and treatment-landscape simulations.

#### Monoculture growth rates

We calibrated the payoff parameters using the mono- and co-culture growth data. In the monoculture limits, *x* = 1 (all leaders) or *x* = 0 (all followers), the model reduces to simple exponential growth of leaders or followers, respectively:

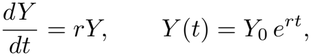

where *r* denotes the net per-capita growth rate (*r* = *α* for leaders, *r* = *δ* for followers) and *Y* denotes the cell population normalized by its value at day 0. Each of the five biological replicates was normalized by its own initial count, so that replicates seeded at different densities can be combined. The parameter vector *θ* = (*r, Y*_0_) was estimated by nonlinear least squares (`lsqcurvefit`, MATLAB),

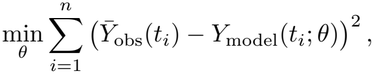

where 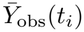 is the mean of the normalized replicates at time *t*_*i*_, with *r* ∈ [0, 1] day^*−*1^ and *Y*_0_ constrained to the range of the normalized data. Allowing *Y*_0_ to deviate from 1 absorbs the short lag after seeding, so that *r* reflects the sustained growth rate over the assay. Parameter uncertainty was quantified by a replicate bootstrap, performed independently for each dataset: the five replicates were resampled with replacement (*B* = 1000), the model was refitted to the mean of each resampled set, and 95% confidence intervals were taken from the 2.5th and 97.5th percentiles of the bootstrap estimates. Reported values of *α* and *δ* are bootstrap means. Because follower growth was unaffected by TGF-*β*1 (overlapping confidence intervals), a single follower growth rate, the untreated value of *δ*, was used in both conditions.

#### Interaction parameters

The interaction parameters *β* and *γ* were estimated from co-cultures seeded at three leader:follower ratios (1:1, 1:2 and 1:5), with and without TGF-*β*1, giving six time series with one replicate each. For each series, the leader fraction *x* = *L/N* and the normalized total population *N/N*_0_ were computed, and the initial conditions were fixed to the data, *x*(0) = *x*_obs_(0) and *N* (0)*/N*_0_ = 1. The growth parameters *α* and *δ* were fixed at the monoculture values. All six series were fitted simultaneously, which allows *β* and *γ* to be estimated separately: *γ* mainly affects populations with many leaders, and *β* populations with many followers. Because *x* and *N/N*_0_ have different scales, residuals were divided by the pooled standard deviation of each variable, *s*_*x*_ and *s*_*N*_, and the joint objective

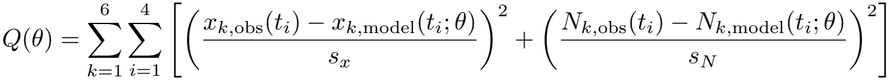

was minimized with `lsqnonlin` (MATLAB), solving the model equations with `ode45`, with *β, γ* ∈ [−2, 3] day^*−*1^. Here *k* indexes the six co-cultures and *t*_*i*_ the four post-seeding time points, giving *n* = 48 fitted data points. We denote the fitting objective by *Q* to distinguish it from the treatment objective *J* (*T*).

To assess sensitivity to the post-plating phase, during which all co-cultures grew almost twofold within one day, the full calibration was repeated with the first day excluded: monocultures and co-cultures were normalized to their day-1 values, *α* and *δ* were re-estimated from days 1–4 of the monocultures, and the four co-culture cases were refitted to days 1–4 (*n* = 36 fitted points), compared by AICc, and bootstrapped as described below. For every fit, we report the interior point *x*^*∗*^ = (*β* − *δ*)*/*[(*β* − *δ*) +(*γ* − *α*)], the game class, the share of bootstrap fits in the same class, and the stable state reached from the observed initial leader fractions (Table 3 and Supplementary Table S2).

#### Effect of TGF-*β*1 on the interactions

To determine whether TGF-*β*1 alters the interactions in addition to *α*, the co-culture data were fitted under four nested cases: *β* and *γ* shared by both conditions (*H*_0_, 2 parameters); only *β* differs between conditions (*H*_*β*_, 3 parameters); only *γ* differs (*H*_*γ*_, 3 parameters); and both differ (*H*_*βγ*_, 4 parameters). The cases were compared using the small-sample Akaike information criterion,

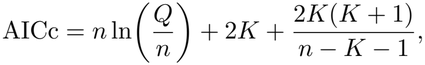

where *K* is the number of fitted parameters plus one for the error variance.

#### Uncertainty quantification

With a single replicate per seeding ratio, replicates cannot be resampled. Parameter uncertainty for the co-culture fits was therefore quantified by a residual bootstrap: for each series and each variable, the residuals of the best fit were centered, inflated by 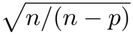 (with *p* the number of fitted parameters), resampled with replacement and added back to the fitted trajectory, and the model was refitted (*B* = 1000). 95% bootstrap confidence intervals were calculated from the 2.5th and 97.5th percentiles of the bootstrap distributions. Under *H*_*βγ*_, the same procedure gave confidence intervals for the TGF-*β*1-induced changes Δ*β* = *β*_TGF_−*β*_untreated_ and Δ*γ* = *γ*_TGF_−*γ*_untreated_. Because each seeding ratio is a single replicate, these intervals quantify parameter uncertainty given the observed trajectories, not replicate-to-replicate biological variability, which would require additional replicates to characterize. Because *α* and *δ* were fixed at their estimates when fitting *β* and *γ*, the co-culture intervals also do not include the uncertainty in the monoculture growth rates.

#### Prediction

Because every seeding ratio has a single replicate, all three ratios were used for parameter estimation, and predictive ability was assessed by leave-one-ratio-out cross-validation. The model (*H*_0_) was fitted to two ratios and used, without refitting, to predict the third, with initial conditions taken from the corresponding experimental data; this was repeated for each ratio. Prediction bands were obtained by bootstrapping the fit to the two training ratios, and prediction error was measured by the weighted objective *Q* on the held-out ratio and compared with its value when that ratio is included in the fit. For each fold, we also checked whether the parameters estimated without the held-out ratio preserve the game classification.

#### Treatment predictions for the calibrated system

To connect the treatment framework to the H1299 data, the single and pairwise perturbations were simulated with the best-supported parameters of each calibration (Table 3): *H*_0_ for the fit including the first day and *H*_*γ*_ for the fit excluding it. As in the calibration, growth is exponential (the factor 1 − *N/K* is omitted), so the results do not depend on an assumed carrying capacity, and because *R*_*N*_ and *R*_*L*_ compare treated with untreated populations, they also do not depend on *N*_0_. Each simulation starts from the measured 1:1 co-culture composition and cell number on the first day of the corresponding fit (day 0 or day 1) and runs for *T* = 15 days. Single-agent doses were optimized on a grid of 101 values in [0, 1] and pairs on a 51 × 51 grid. In addition to *R*_*N*_ (*T*) and *S*_*L*_(*T*), we report the reduction in the absolute number of leaders,

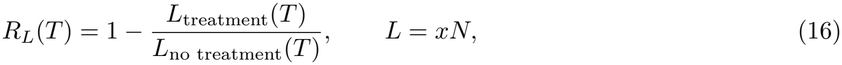

since a treatment can raise the leader fraction while lowering the number of leaders, or the reverse.

### Parameter identifiability

Structural identifiability was assessed with STRIKE-GOLDD (v4.2.0) [20, 21], which confirmed that the model parameters are structurally identifiable, both locally and globally. Practical identifiability was evaluated with the profile-likelihood method [22], as in our previous work [23].

For practical identifiability, we used the same observation structure and weighting as in the calibration objective. Monoculture parameters *α* and *δ* were assessed from the corresponding monoculture data, using the normalized cell population *Y* (*t*) = *N* (*t*)*/N* (0) of all five replicates. The co-culture interaction parameters *β* and *γ* were assessed from the joint fit of all six co-cultures (1:1, 1:2 and 1:5 leader:follower, with and without TGF-*β*1), using both the leader fraction *x*(*t*) and the normalized total population *N* (*t*)*/N*_0_, with *α* and *δ* fixed at their monoculture estimates. We assume that the observations are generated from the model predictions with independent Gaussian measurement errors,

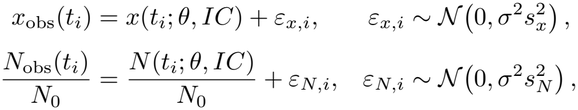

where *x*_obs_(*t*_*i*_) and *N*_obs_(*t*_*i*_) denote the observed leader fraction and total cell population at time *t*_*i*_, *x*(*t*_*i*_; *θ, IC*) and *N* (*t*_*i*_; *θ, IC*) the corresponding model predictions, *θ* the vector of estimated parameters, and *IC* the initial conditions, which are fixed to the data. The error scale of each variable is proportional to its pooled standard deviation, *s*_*x*_ or *s*_*N*_, matching the weighting of the calibration objective *Q*(*θ*), and the common factor *σ*^2^ is estimated from the data. Maximizing over *σ*^2^ gives the profiled log-likelihood

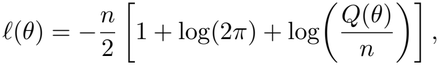

with *n* = 48 fitted co-culture data points (six series, four post-seeding time points, two variables). Because these 48 observations come from six cultures, with leader fraction and total population measured in the same samples, treating their errors as independent is an approximation, and the AICc values and confidence intervals should be interpreted with this in mind. For the monoculture experiments, only the normalized population is observed, 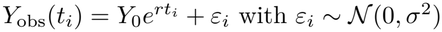 with *ε*_*i*_ ~ N(0, *σ*^2^), and the likelihood takes the same form with *Q* replaced by the sum of squared residuals over all replicates and time points.

Practical identifiability is evaluated using the univariate profile log-likelihood. For parameter *θ*_*j*_, the profile log-likelihood is defined as

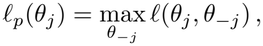

where *θ*_*−j*_ denotes all other estimated parameters: the initial size *Y*_0_ (constrained to the range of the normalized data) for the monoculture rates *α* and *δ*, and the other interaction parameter for *β* and *γ*, which are shared by both conditions (case *H*_0_). To assess whether TGF-*β*1 alters the interactions, we also profiled the changes Δ*β* = *β*_TGF_ − *β*_untreated_ and Δ*γ* = *γ*_TGF_ − *γ*_untreated_ under the alternative cases *H*_*β*_, *H*_*γ*_ and *H*_*βγ*_, re-optimizing the remaining interaction parameters. A parameter is considered practically identifiable if its profile log-likelihood has a well-defined maximum and crosses the 95% confidence threshold, 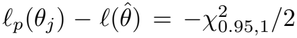, on both sides of the optimum; the intersections define the 95% profile-likelihood confidence intervals. The joint 95% confidence region of (*β, γ*) was obtained from the two-dimensional likelihood surface with threshold 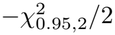.

These identifiability results are conditional on the assumed model and observation structure, including *α* and *δ* fixed at their monoculture estimates. The resulting profiles are shown in Supplementary Fig. S11.

### Sensitivity Analysis

To evaluate the robustness of the model predictions and of the inferred evolutionary game classification, local and global sensitivity analyses were performed using the calibrated parameters: *α* for each condition, and *β, γ* and *δ* shared by both conditions. For the local analysis, a one-at-a-time (OAT) approach [23] was used in which each payoff parameter (*α, β, γ, δ*) was independently perturbed by ±10% around its fitted value while the others were held fixed. For each perturbation, the model was re-solved over the assay window from the 1:1 leader:follower initial condition, and the sensitivity index was quantified as the relative *L*_2_ deviation of the perturbed trajectory from the baseline solution,

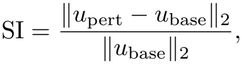

evaluated separately for the leader fraction *u* = *x*(*t*) and the total cell population *u* = *N* (*t*) in both experimental conditions (Supplementary Fig. S10A–D).

The robustness of the game classification was then assessed directly from the payoff inequalities that define each regime. Because the regime depends only on the signs of *β* − *δ* and *γ* − *α*, the distance to the nearest boundary is available in closed form, and we report the symmetric perturbation required to reach each boundary. We additionally verified that the classification is preserved under (i) the ±10% OAT perturbations above, (ii) Monte Carlo sampling in which all four parameters were varied jointly within ±25% of their fitted values (*n* = 4000), and (iii) the worst corner of the bootstrap confidence intervals of Table 3, taken simultaneously across all four parameters. These results are shown in the (*β* − *δ, γ* − *α*) plane in Supplementary Fig. S10E–F. The sensitivity to the post-plating phase is assessed separately by the day-1 calibration described above.

## Data availability

The growth data used for model calibration and all code used for parameter estimation, identifiability and sensitivity analysis, and simulation are available at https://github.com/Jiang-Lab/Leader-Follower-Game-Theory.

## Supplementary Information

### Stability analysis for growth-limited evolutionary steady states

With density-limited growth, the leader fraction satisfies

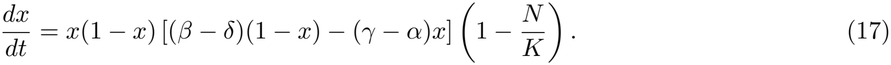

For *N < K*, the logistic factor is strictly positive and therefore does not change the sign of selection. Consequently, the evolutionary fixed points and their stability conditions are identical to those of the standard replicator equation. The logistic term changes the rate at which these states are approached, but not their stability classification.

The evolutionary equilibria are

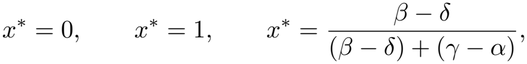

where the interior equilibrium exists when 0 *< x*^*∗*^ *<* 1.

Let

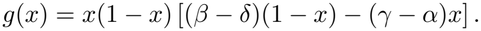

Then

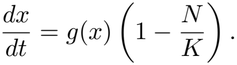

For *N < K*, stability is determined by the sign of *g*^*′*^(*x*^*∗*^), since 1 − *N/K >* 0. Thus,

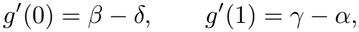

and

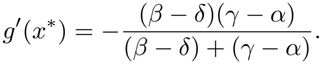

**Table S1:**
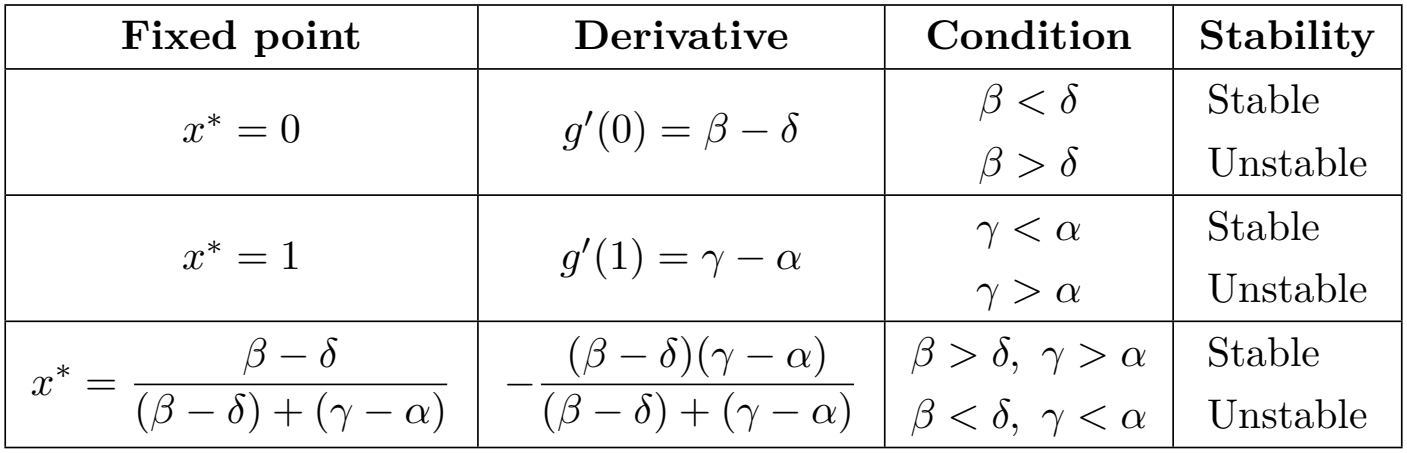
Evolutionary fixed points and their stability for *N < K*. The common logistic factor (1 *− N/K*) is positive below carrying capacity and therefore does not alter the sign of selection or the game classification. It only changes the rate at which the evolutionary equilibria are approached.

| **Fixed point** | **Derivative** | **Condition** | **Stability** |
|---|---|---|---|
| *x*<sup>\*</sup> = 0 | *g*′(0) = *β* − *δ* | *β* < *δ* | Stable |
|  |  | *β* > *δ* | Unstable |
| *x*<sup>\*</sup> = 1 | *g*′(1) = *γ* − *α* | *γ* < *α* | Stable |
|  |  | *γ* > *α* | Unstable |
| $x^* = \frac{\beta - \delta}{(\beta - \delta) + (\gamma - \alpha)}$ | $-\frac{(\beta - \delta)(\gamma - \alpha)}{(\beta - \delta) + (\gamma - \alpha)}$ | *β* > *δ*, *γ* > *α* | Stable |
|  |  | *β* < *δ*, *γ* < *α* | Unstable |

Based on the above fixed points and their stability analysis Table S1, different games are determined and given in the main text file.

#### Evolutionary fixed points shape the population dynamics

At an evolutionary fixed point, the phenotype composition is constant and the mean fitness becomes constant. The population equation therefore reduces to a logistic equation,

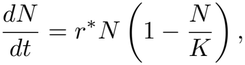

where *r*^*∗*^ is the mean fitness evaluated at the corresponding evolutionary state. Hence,

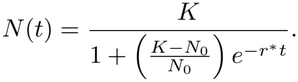

For the three evolutionary states,

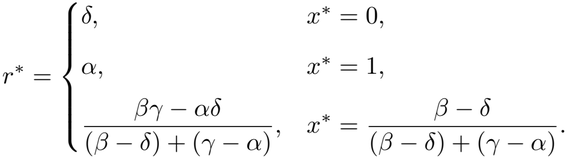

Thus, the evolutionary equilibrium determines the effective growth rate, whereas the logistic term determines how that growth is limited as the population approaches the carrying capacity.

The above stability classification applies for *N < K*. At the carrying capacity, however,

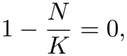

and therefore

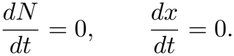

Thus, once the population reaches *N* = *K*, the model no longer permits further population growth or phenotypic selection. This does not introduce a new evolutionary game equilibrium; rather, it reflects growth saturation generated by the common density-dependent factor. As *N* approaches *K*, selection progressively slows and the phenotype composition becomes effectively frozen near the state reached before the remaining evolutionary time is exhausted.

### Supplementary discussion on leader–follower evolutionary game theory

Evolutionary game theory (EGT) provides a natural framework for modeling heterogeneous tumor populations whose growth depends not only on intrinsic phenotype-specific properties, but also on interactions among phenotypes. In this framework, cellular phenotypes are treated as strategies, and their fitness depends on the composition of the population. EGT has been used to study tumor progression, treatment response, adaptive therapy, and experimental predictions in cancer [24, 25, 26, 27]. For example, evolutionary game models have been used to motivate adaptive therapy strategies that delay resistance, reduce drug exposure, and prolong progression-free survival in metastatic cancer [25]. EGT has also been applied to treatment decision-making by modeling interactions between physicians and cancer cells [28], interactions among cancer subclones such as glycolytic cells, vascular overproducers, and defectors [29], and interactions between drug-sensitive and drug-resistant cell populations in optimal-control formulations [30].

In the present study, we use EGT to represent leader and follower cells as two interacting phenotypic strategies. The payoff entries describe effective growth contributions from self-type and cross-type interactions, and treatment is represented abstractly as perturbations to these growth or interaction terms. This formulation is not intended to assign each therapy to a single molecular mechanism. Rather, it provides a compact way to ask how different ecological modes of intervention (e.g., reducing leader growth, follower growth, leader support to followers, or follower support to leaders) affect cell population and leader enrichment. When calibrated with patient- or sample-specific in vitro growth data, such a framework could help generate experimentally testable hypotheses about which intervention classes are most likely to reduce tumor growth while avoiding enrichment of invasion-associated leader cells.

Nash equilibrium provides a useful conceptual link between the payoff matrix and the evolutionary outcomes of the model. At a Nash equilibrium, no phenotype can improve its fitness by unilaterally changing strategy in the current population context. In the leader–follower game, mixed Nash equilibria occur when the fitnesses of leaders and followers are equal,

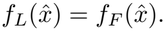

An evolutionarily stable strategy (ESS) is a stronger concept: an equilibrium strategy or population composition must also resist invasion by rare alternative phenotypes. Thus, Nash equilibria define self-consistent leader–follower population states, whereas ESS analysis identifies which of these states are evolutionarily robust. In our model, the Snowdrift regime yields a stable mixed equilibrium that is both a Nash equilibrium and an ESS, corresponding to robust leader–follower coexistence. Harmony and Prisoner’s Dilemma each yield a single stable pure-strategy ESS, corresponding to leader dominance and follower dominance, respectively. Coordination games possess two locally stable pure equilibria separated by an unstable mixed Nash equilibrium, implying that the long-term outcome is history-dependent and determined by the initial leader–follower composition. This Nash-to-ESS interpretation links the mathematical classification of games to biologically interpretable tumor states, including stable coexistence, phenotype dominance, and bistable dependence on initial conditions. These game classifications are consistent with the mathematical framework presented in [10].

The growth-limited evolutionary game formulation used here is closely related to, but distinct from, density-dependent Lotka–Volterra models. In our model, leader and follower abundances satisfy

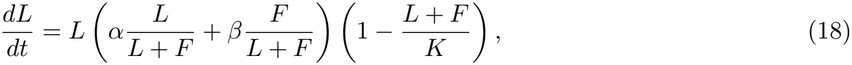

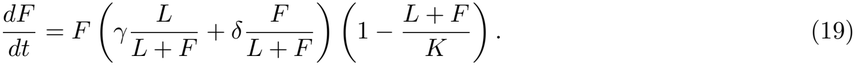

Under this convention, *α* represents the effective leader growth/payoff in the leader-only limit, and *δ* represents the effective follower growth/payoff in the follower-only limit. Therefore, monoculture growth data provide natural estimates of *α* and *δ*. The off-diagonal entries *β* and *γ* describe effective cross-type growth contributions: *β* is the payoff to leaders in the presence of followers, and *γ* is the payoff to followers in the presence of leaders.

This differs from a generalized Lotka-Volterra model of the form

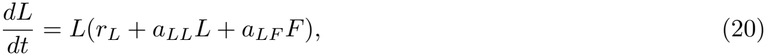

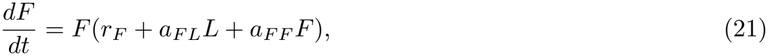

where *r*_*L*_ and *r*_*F*_ are intrinsic low-density growth rates and *a*_*LL*_ and *a*_*FF*_ are density-dependent self-interaction coefficients. In that setting, monoculture growth data would generally inform both intrinsic growth and self-interaction terms, depending on the range of observed densities. By contrast, in the frequency-dependent game model, the payoff entries are effective composition-dependent per-capita growth rates rather than density-dependent interaction coefficients. Thus, the diagonal payoff entries *α* and *δ* should not be interpreted as Lotka–Volterra self-limitation terms.

The classical predator-prey Lotka-Volterra system is a special case in which the cross-interactions have opposite signs and, under appropriate transformations, can yield conserved quantities and neutral cycles. Our leader–follower model does not assume this predator-prey or antisymmetric interaction structure. Instead, its qualitative behavior is organized by the fixed points of the frequency dynamics, including boundary equilibria corresponding to leader or follower dominance and possible internal equilibria corresponding to leader–follower coexistence. This distinction is important because the game regime is determined by relative payoff inequalities, not by density-dependent carrying-capacity or predator-prey assumptions.

### Growth-limited evolutionary time and the finite selection budget

#### Finite evolutionary time

Because the logistic factor multiplies both population growth and phenotypic selection, approaching carrying capacity also slows evolutionary change. Defining

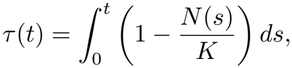

the population equation becomes

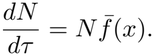

Although physical time continues indefinitely, the evolutionary time available before saturation is finite. Integrating 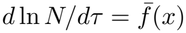 until *N* → *K* gives

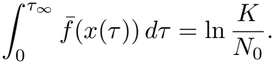

Thus, the game determines the direction and stable state of phenotypic selection, whereas the finite growth range ln(*K/N*_0_) limits how far the population can evolve toward that state. If saturation occurs before convergence, the composition freezes short of the replicator equilibrium. Consequently, the long-term phenotype fraction depends not only on the game and initial composition, but also on the amount of growth remaining before the population reaches carrying capacity. Hence

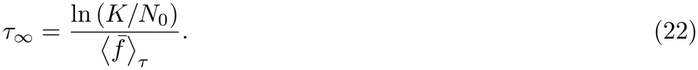

where *τ*_*∞*_ is measured in days and 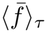 is the mean fitness averaged over evolutionary time. The payoff parameters influence *τ*_*∞*_ through the mean fitness

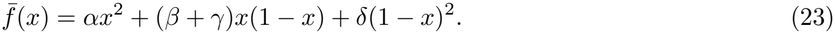

At fixed composition,

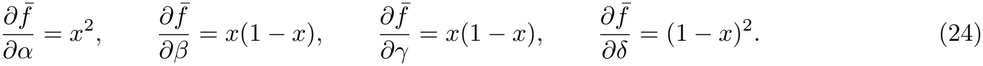

Thus, *α* controls growth most strongly in leader-rich states, *δ* in follower-rich states, and the cross-type payoffs *β* and *γ* in mixed populations.

Near a stable attractor *x*^*∗*^ with asymptotic mean fitness 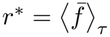, the evolutionary-time Eq. (22) becomes

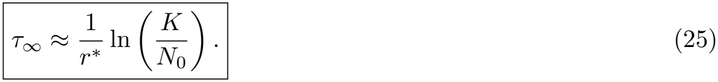

Therefore,

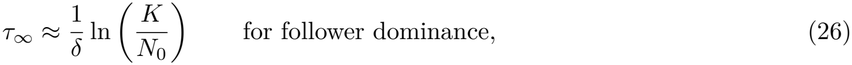

and

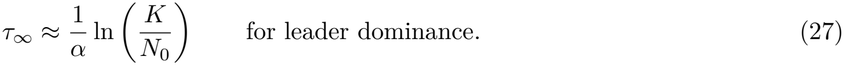

For stable coexistence,

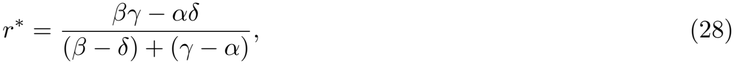

so that

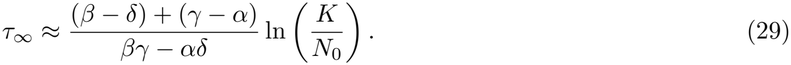

**Table S2:** Parameter estimates for the remaining co-culture fitting cases, with and without the first day after plating. The four cases differ in which interaction parameters may depend on TGF-*β*1: neither (*H*_0_), only *β* (*H*_*β*_), only *γ* (*H*_*γ*_), or both (*H*_*βγ*_). The best case of each fit (*H*_0_ including the first day, *H*_*γ*_ excluding it) is given in Table 3, together with the monoculture estimates of *α* and *δ* that are fixed in these fits. **(A) Including the first day**: days 0–4, every series normalized to its day-0 value (*n* = 48 fitted points). **(B) Excluding the first day**: days 1–4, every series normalized to its day-1 value (*n* = 36). ΔAICc is relative to the best case of the same fit. Values in brackets are 95% residual-bootstrap confidence intervals (*B* = 1000); an entry spanning both conditions is a shared parameter. *x*^*∗*^ = (*β − δ*)*/*[(*β − δ*) + (*γ − α*)]. In every case, 100% of the bootstrap fits fall in the same game class as the best fit. Including the first day, every case is a Prisoner’s Dilemma with *x*^*∗*^ outside [0, 1], so *x* = 0 is the only stable state. Excluding it, every case is a Coordination game whose threshold *x*^*∗*^ lies above all observed initial leader fractions (*x*_0_ *≤* 0.45), so the population converges to *x* = 0. The predicted outcome is therefore the same in every case. Monoculture follower growth with TGF-*β*1 (not used): 0.4446 [0.3915, 0.4785] including and 0.5782 [0.4427, 0.6879] excluding the first day (day^*−*1^).

| **Parameter (day<sup>−1</sup>)** | **Untreated** | **+TGF-*β*1** |
|---|---|---|
| **(A) Including the first day** (days 0–4): Prisoner's Dilemma, *x* → 0 from any *x*<sub>0</sub> |  |  |
| *H<sub>β</sub>: only β changes* (ΔAICc = 2.30) |  |  |
| *β* | 0.130 [0.084, 0.167] | 0.114 [0.059, 0.158] |
| *γ* | 0.764 [0.692, 0.824] |  |
| *x*<sup>\*</sup> | −4.8 (outside [0, 1]) | −1.1 (outside [0, 1]) |
| *H<sub>γ</sub>: only γ changes* (ΔAICc = 2.34) |  |  |
| *β* | 0.123 [0.085, 0.154] |  |
| *γ* | 0.757 [0.669, 0.833] | 0.773 [0.649, 0.870] |
| *x*<sup>\*</sup> | −6.1 (outside [0, 1]) | −1.0 (outside [0, 1]) |
| *H<sub>βγ</sub>: both change* (ΔAICc = 4.75) |  |  |
| *β* | 0.130 [0.078, 0.171] | 0.114 [0.054, 0.156] |
| *γ* | 0.757 [0.663, 0.830] | 0.774 [0.641, 0.865] |
| *x*<sup>\*</sup> | −5.3 (outside [0, 1]) | −1.0 (outside [0, 1]) |
| **(B) Excluding the first day** (days 1–4): Coordination, *x* → 0 for all observed *x*<sub>0</sub> |  |  |
| *H*<sub>0</sub>*: neither changes* (ΔAICc = 3.81) |  |  |
| *β* | −0.151 [−0.194, −0.110] |  |
| *γ* | −0.096 [−0.166, −0.027] |  |
| *x*<sup>\*</sup> | 0.61 [0.58, 0.64] | 0.80 [0.75, 0.87] |
| *H<sub>β</sub>: only β changes* (ΔAICc = 6.00) |  |  |
| *β* | −0.172 [−0.239, −0.116] | −0.123 [−0.162, −0.086] |
| *γ* | −0.101 [−0.177, −0.035] |  |
| *x*<sup>\*</sup> | 0.61 [0.59, 0.64] | 0.79 [0.74, 0.85] |
| *H<sub>βγ</sub>: both change* (ΔAICc = 1.65) |  |  |
| *β* | −0.109 [−0.169, −0.054] | −0.202 [−0.252, −0.153] |
| *γ* | 0.032 [−0.054, 0.099] | −0.287 [−0.386, −0.194] |
| *x*<sup>\*</sup> | 0.67 [0.63, 0.72] | 0.68 [0.63, 0.73] |

**Table S3:** Best single and pairwise treatments for the calibrated H1299 system under both calibrations (days 0–4 and days 1–4). Each treatment lowers one or two parameters, *p →* (1*−d*)*p*, where *d* is the dose. It is applied for 15 days, and the results are compared with no treatment. Each simulation uses the best-supported parameters of its fit (*H*_0_ for the fit including the first day, *H*_*γ*_ for the fit excluding it; Table 3) and, as in the fit, exponential growth with no carrying capacity. It starts from the measured cell counts of the 1:1 co-culture on the first day of that fit. For the fit including the first day, this is day 0: 4.5 *×* 10^5^ leaders out of 8.7 *×* 10^5^ cells (*x*_0_ = 0.52), the same in both conditions. For the fit excluding the first day, this is day 1: *x*_0_ = 0.45 and *N*_0_ = 1.7 *×* 10^6^ untreated, and *x*_0_ = 0.43 and *N*_0_ = 1.9 *×* 10^6^ with TGF-*β*1. For pairs, doses are listed in the same order as the treatments. *R*_*N*_, reduction in total cell number; *x*(*T*), leader fraction at day 15; *R*_*L*_, reduction in the number of leaders (a negative value means more leaders than without treatment); 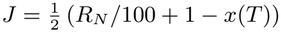. Without treatment, *x*(*T*) *<* 0.01 in all four cases. Single, best single treatment; Pair 1 and Pair 2, best and second-best pair; Cond., condition. *R*_*x*_*β* + *R*_*x*_*δ* gets its own row only where it is neither Pair 1 nor Pair 2.

| Fit | Cond. | Treatment | Dose(s) | *R<sub>N</sub>* (%) | *x*(*T*) | *R<sub>L</sub>* (%) | *J* |
|---|---|---|---|---|---|---|---|
| Including first day | untreated | Single: *R<sub>x</sub>δ* | 0.52 | 88.0 | 0.087 | −44.8 | 0.896 |
|  |  | Pair 1: *R<sub>x</sub>β* + *R<sub>x</sub>δ* | 1.00, 0.60 | 94.9 | 0.039 | 72.5 | 0.955 |
|  |  | Pair 2: *R<sub>x</sub>α* + *R<sub>x</sub>δ* | 1.00, 0.58 | 94.8 | 0.057 | 58.3 | 0.945 |
|  | +TGF-*β*1 | Single: *R<sub>x</sub>δ* | 0.58 | 93.1 | 0.068 | 0.2 | 0.932 |
|  |  | Pair 1: *R<sub>x</sub>β* + *R<sub>x</sub>δ* | 1.00, 0.66 | 96.8 | 0.032 | 78.7 | 0.968 |
|  |  | Pair 2: *R<sub>x</sub>α* + *R<sub>x</sub>δ* | 1.00, 0.60 | 94.5 | 0.062 | 28.6 | 0.942 |
| Excluding first day | untreated | Single: *R<sub>x</sub>δ* | 0.48 | 98.4 | 0.011 | −113.7 | 0.987 |
|  |  | Pair 1: *R<sub>x</sub>α* + *R<sub>x</sub>δ* | 1.00, 0.62 | 99.3 | 0.007 | 34.1 | 0.993 |
|  |  | Pair 2: *R<sub>x</sub>β* + *R<sub>x</sub>δ* | 0.00, 0.48 | 98.4 | 0.011 | −113.7 | 0.987 |
|  | +TGF-*β*1 | Single: *R<sub>x</sub>δ* | 0.51 | 99.1 | 0.008 | −33.7 | 0.991 |
|  |  | Pair 1: *R<sub>x</sub>α* + *R<sub>x</sub>δ* | 1.00, 0.54 | 99.2 | 0.007 | −6.2 | 0.992 |
|  |  | Pair 2: *R<sub>x</sub>γ* + *R<sub>x</sub>δ* | 1.00, 0.62 | 99.2 | 0.008 | −24.2 | 0.992 |
|  |  | *R<sub>x</sub>β* + *R<sub>x</sub>δ* | 0.00, 0.52 | 99.2 | 0.009 | −35.2 | 0.991 |

**Figure S1:**
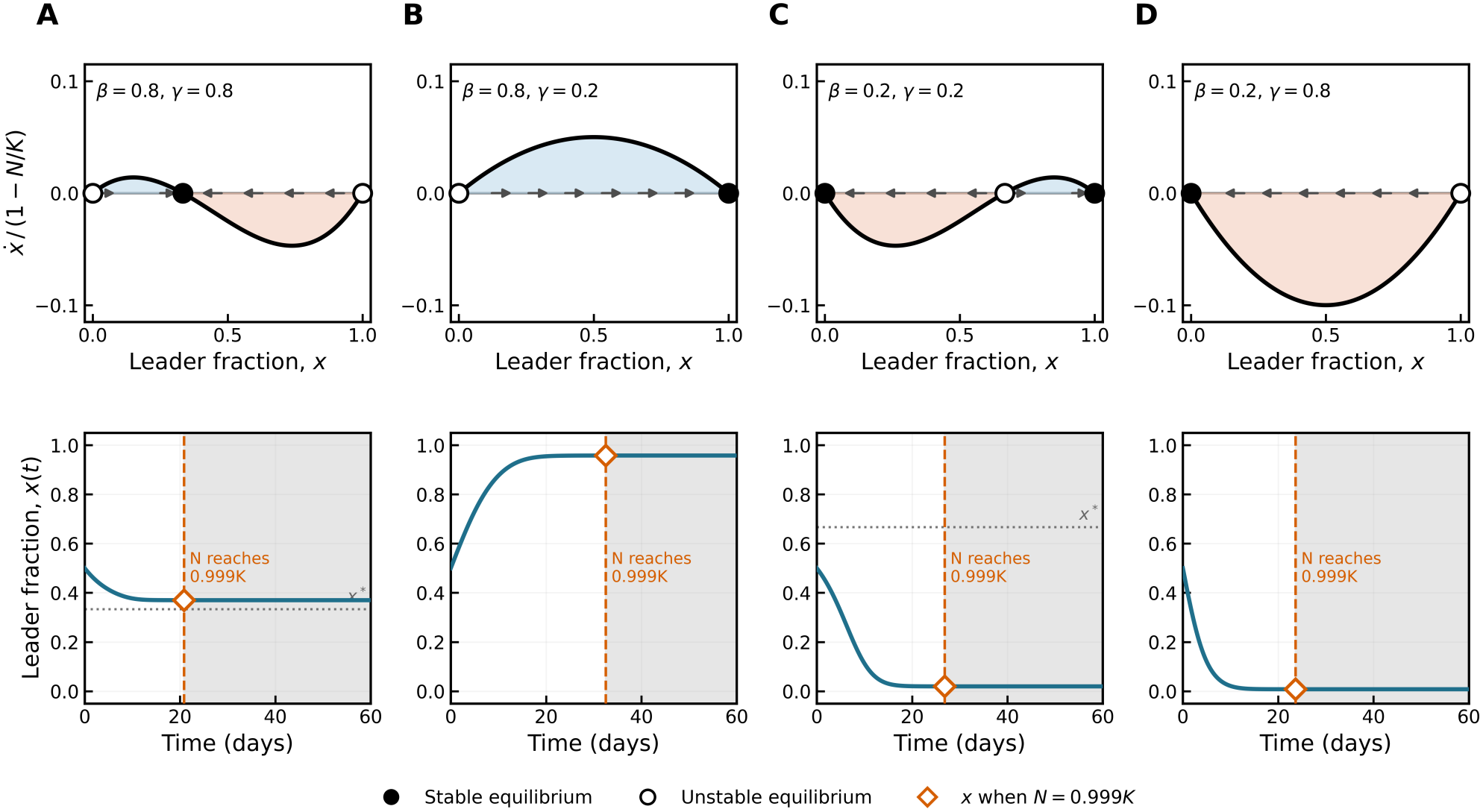
Evolutionary phase lines for the four leader–follower game regimes under growth-coupled logistic regulation. **Top row:** phase-line diagrams showing the direction of selection on the leader fraction *x* in each canonical regime. The plotted quantity is 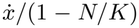 because the density factor (1 *− N/K*) is strictly positive for *N < K* and independent of *x*, it rescales the curve but leaves the equilibria, their stability, and the direction of flow unchanged. Filled and open circles denote stable and unstable equilibria; arrows indicate the direction of evolution; blue and orange shading mark regions of positive and negative 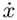. **A**. Snowdrift has a stable mixed equilibrium at *x*^*∗*^ = 0.33 corresponding to leader–follower coexistence. **B**. Harmony has a globally stable leader-dominated state. **C**. Coordination has two stable boundary equilibria separated by an unstable interior threshold at *x*^*∗*^ = 0.67, producing initial-condition-dependent outcomes. **D**. Prisoner’s Dilemma has a globally stable follower-dominated state. **Bottom row:** corresponding time courses of *x*(*t*) for the coupled system from *N* (0) = 10^7^ cells at *x*(0) = 0.5, with *K* = 10^10^. Dashed vertical lines and diamonds mark the time at which the population reaches *N* = 0.999*K*; beyond this point (1 *− N/K*) *→* 0, evolution is arrested, and the composition is effectively frozen (gray region). Saturation occurs after 21–33 days depending on regime, at which time *x*(*t*) lies within 0.04 of its asymptotic value: growth coupling therefore halts compositional change slightly before the equilibrium is reached, without altering which equilibrium the system is approaching. Dotted horizontal lines mark *x*^*∗*^ where an interior equilibrium exists, which is stable for Snowdrift and unstable for coordination. *α* = 0.4 and *δ* = 0.6 throughout.

**Figure S2:**
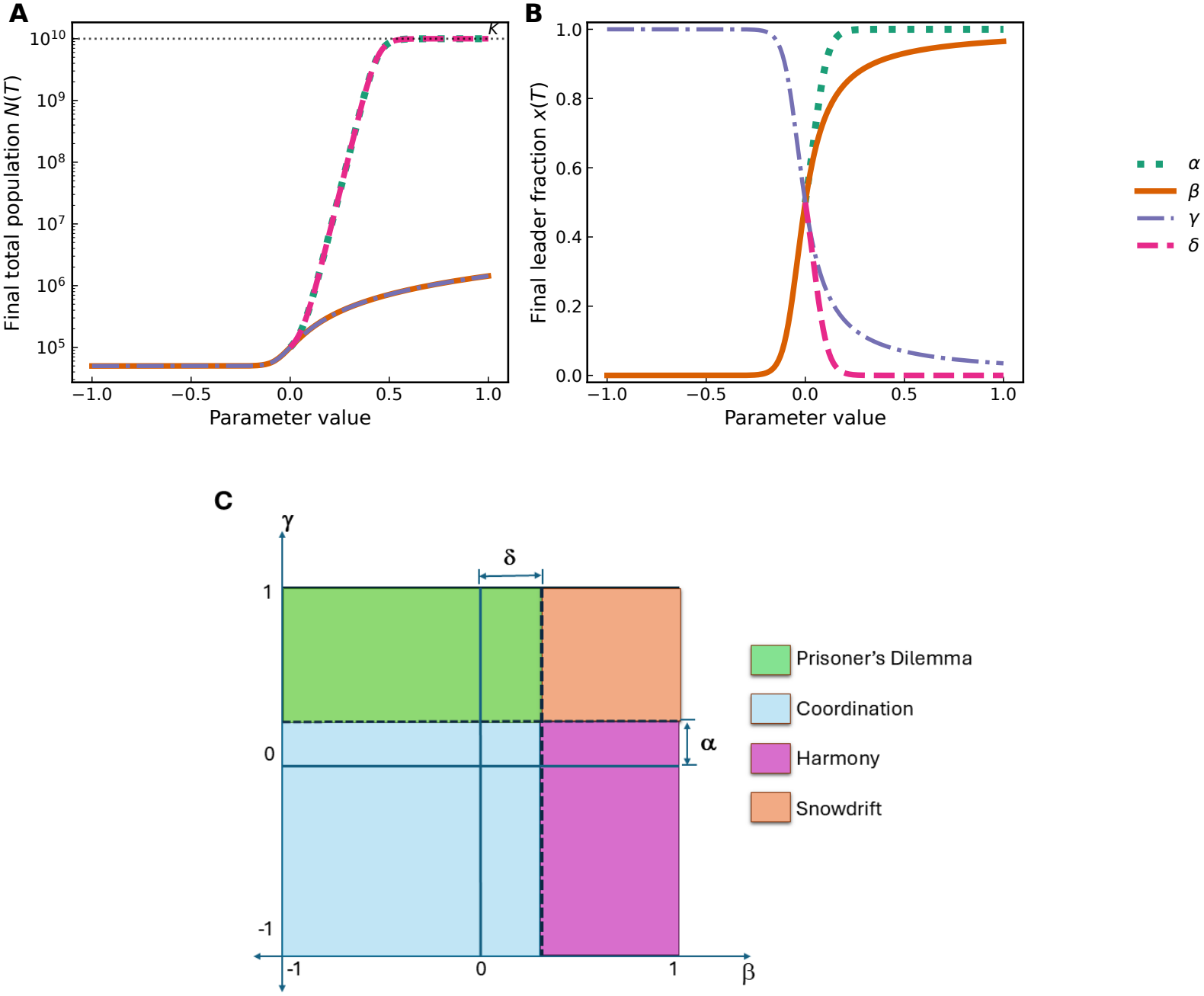
Effect of individual payoff parameters on population dynamics and leader fraction in the logistic model. A, B. To isolate the effect of each payoff entry, one parameter was varied at a time while the other three were set to zero, removing the confounding influence of the other interactions. The intrinsic-growth parameters *α* and *δ* were swept over [0, 1] and the cross-type parameters *β* and *γ* over [*−*1, 1]. Each panel overlays the four single-parameter sweeps. Population and leader–follower dynamics are regulated by the logistic term 1 *− N/K*, which slows change as the population approaches *K* = 10^10^. **A**. Final total population *N* (*T*) as a function of the varied parameter. **B**. Final leader fraction *x*(*T*): increasing the leader-fitness parameters *α* or *β* drives the population toward leader dominance (*x →* 1), whereas increasing the follower-fitness parameters *γ* or *δ* drives it toward follower dominance (*x →* 0). **C**. Game classification in the (*β, γ*) plane. Here *β* and *γ* are varied jointly while *α* = 0.4 and *δ* = 0.6 are held fixed at their baseline values, showing how the two cross-type parameters together determine which of the four regimes the system occupies.

**Figure S3:**
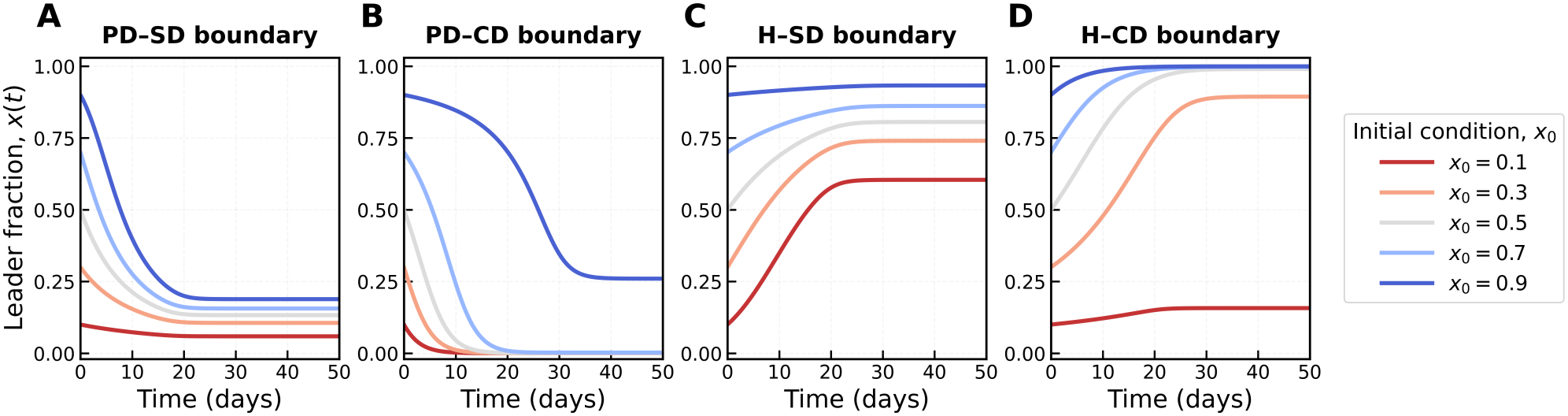
Leader fraction dynamics along boundaries between game regimes. Panels **A**–**D** show the temporal evolution of the leader fraction *x*(*t*) for multiple initial conditions along the four boundaries separating the Prisoner’s Dilemma (PD), Snowdrift (SD), Coordination (CD), and Harmony (H) games. Along the PD–SD and PD–CD boundaries, the leader fraction converges to *x* = 0, indicating follower dominance. Along the H–SD and H–CD boundaries, the leader fraction converges to *x* = 1, indicating leader dominance. Thus, boundary dynamics inherit the qualitative behavior of the dominant adjacent regime, with PD dominating along its boundaries and H dominating along its boundaries.

**Figure S4:**
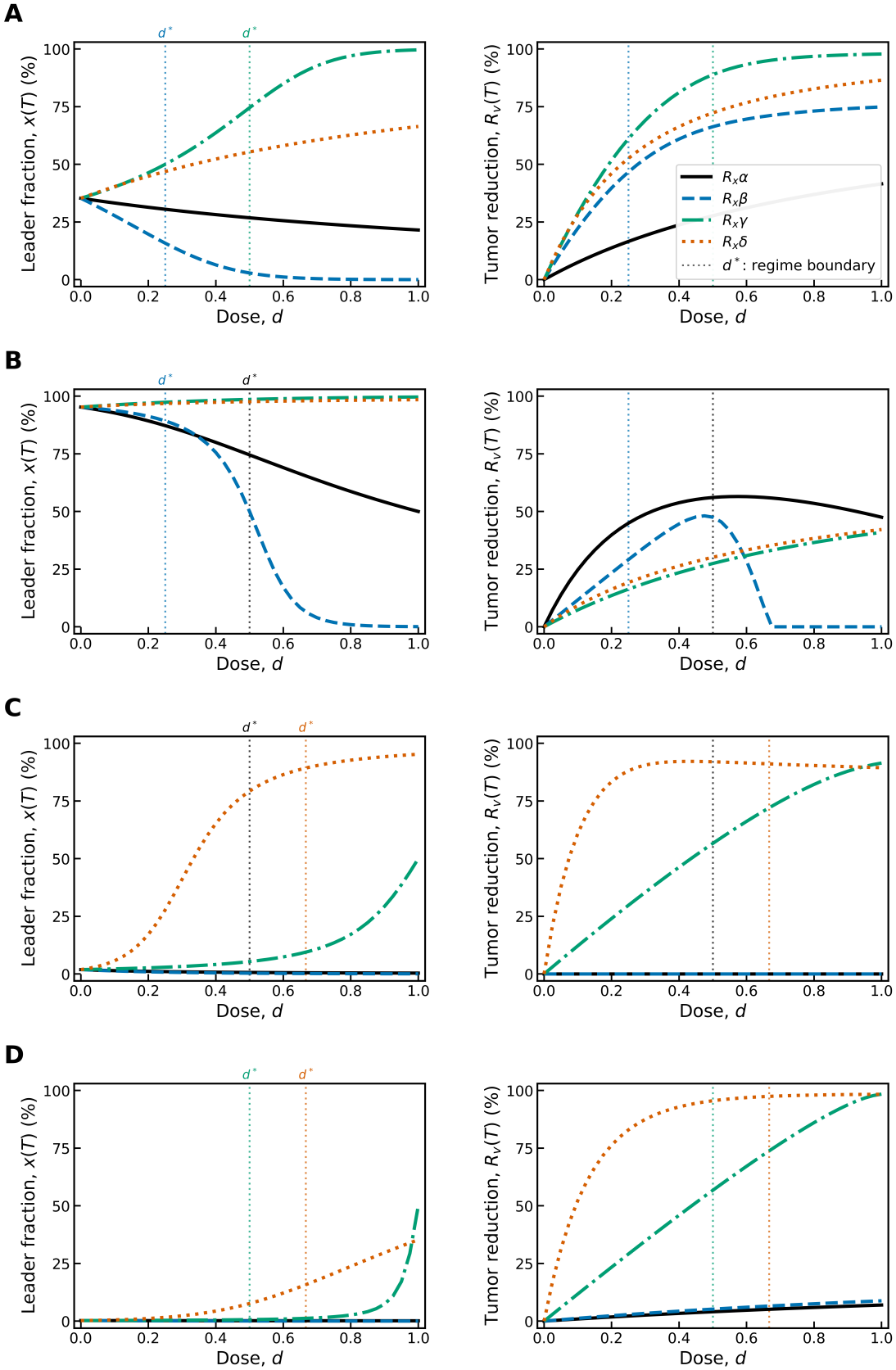
Single treatment perturbations produce regime-dependent trade-offs between tumor reduction and leader suppression. All simulations were run to *T* = 15 days from *N* (0) = 10^5^ cells with an initial leader fraction *x*(0) = 0.5. For each game regime, the left panel shows the final leader fraction *x*(*T*), and the right panel shows the cell population reduction *R*_*N*_ (*T*), both as functions of dose *d*. Note that the left panels plot *x*(*T*) directly, whereas the *y*-axis of Fig. 3 plots its complement 1 *− x*(*T*), so that leader suppression increases upward in that figure. Because each perturbation rescales a single payoff entry, a sufficiently large dose can reverse one of the two inequalities defining the game regime, *β ≷ δ* and *γ ≷ α*, thereby moving the system into a different regime rather than along a fixed trade-off. The corresponding crossing doses are *R*_*x*_*α* : *d*^*∗*^ = 1 *− γ/α, R*_*x*_*β* : *d*^*∗*^ = 1 *− δ/β, R*_*x*_*γ* : *d*^*∗*^ = 1 *− α/γ*, and *R*_*x*_*δ* : *d*^*∗*^ = 1 *− β/δ*. Each expression is defined only when the corresponding ratio lies in (0, 1), so exactly two of the four perturbations cross a regime boundary in any given game. Dotted vertical lines mark these thresholds and are colored according to treatment class. **A**. Snowdrift (*β* = 0.8, *γ* = 0.8): *R*_*x*_*β* crosses into Prisoner’s Dilemma at *d*^*∗*^ = 0.25, eliminating leaders, whereas *R*_*x*_*γ* crosses into Harmony at *d*^*∗*^ = 0.50, where leaders instead become dominant. **B**. Harmony (*β* = 0.8, *γ* = 0.2): *R*_*x*_*β* crosses into Coordination at *d*^*∗*^ = 0.25, and *R*_*x*_*α* crosses into Snowdrift at *d*^*∗*^ = 0.50. Just beyond *d*^*∗*^ = 0.25, the unstable threshold *x*^*∗*^ still lies below *x*(0) = 0.5, so leaders remain dominant; they are eliminated only once *x*^*∗*^ crosses the initial leader fraction at the basin-transition dose *d*_*b*_ = 0.5. The surviving population then expands at the follower rate *δ* = 0.6 rather than the leader rate *α* = 0.4, so tumor reduction falls to zero at *d* = 1. **C**. Coordination (*β* = 0.2, *γ* = 0.2): *R*_*x*_*α* crosses into Prisoner’s Dilemma at *d*^*∗*^ = 0.50, whereas *R*_*x*_*δ* crosses into Harmony at *d*^*∗*^ = 0.67, where *δ* falls below *β*. For *R*_*x*_*δ*, the leader enrichment begins earlier, at the basin-transition dose *d*_*b*_ = 1*/*3, where *x*^*∗*^ falls below *x*(0). **D**. Prisoner’s Dilemma (*β* = 0.2, *γ* = 0.8): *R*_*x*_*γ* crosses into Coordination at *d*^*∗*^ = 0.50, whereas *R*_*x*_*δ* crosses into Snowdrift at *d*^*∗*^ = 0.67, after which leaders recover toward the interior equilibrium *x*^*∗*^ = (*β − δ*)*/*[(*β − δ*) + (*γ − α*)] = 1*/*3. In all panels, *α* = 0.4 and *δ* = 0.6. Response reversals occur at the regime-transition dose *d*^*∗*^, except where treatment passes through Coordination (*R*_*x*_*β* in Harmony and *R*_*x*_*δ* in Coordination), where they begin at the basin-transition dose *d*_*b*_. The best single treatment therefore depends not only on whether tumor reduction and leader suppression are aligned or opposed by the underlying game, but also on whether the dose is sufficiently large to change the game regime or the basin of attraction. *R*_*x*_*β* drives the system toward follower dominance, favoring leader suppression at the cost of tumor control when *δ > α*, whereas *R*_*x*_*δ* drives the system toward leader dominance, favoring tumor control at the cost of leader enrichment. Optimal single-agent doses are therefore intermediate rather than maximal in the Coordination and Prisoner’s Dilemma regimes.

**Figure S5:**
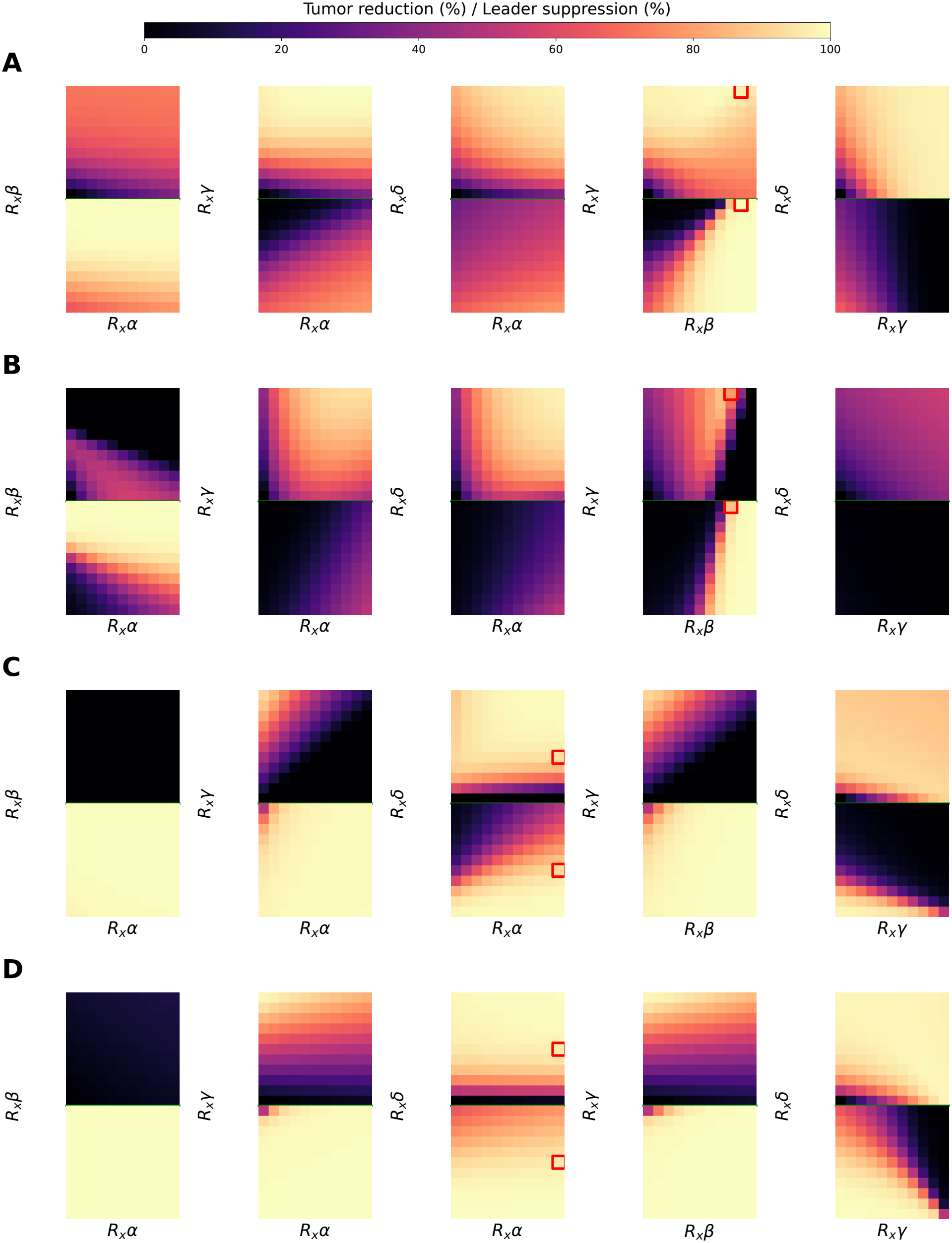
Pairwise combination-treatment landscapes across game regimes at *T* = 15 days. The five pairwise payoff perturbations not shown in Fig. 4 are evaluated over the full two-dimensional dose range for **A**, Snowdrift; **B**, Harmony; **C**, Coordination; and **D**, Prisoner’s Dilemma. Within each treatment-pair composite, the upper heatmap shows tumor reduction *R*_*N*_ (*T*) relative to the untreated population and the lower heatmap shows leader suppression *S*_*L*_(*T*) = 1 *− x*(*T*), both in percent, as in Fig. 4. The red open square identifies the dose combination with the largest joint objective *J* (*T*) = ^1^/_2_ (*R*_*N*_ (*T*)*/*100 + *S*_*L*_(*T*)). Comparison across treatment pairs demonstrates that combination efficacy is structured by the underlying evolutionary game: perturbations that strongly reduce population growth do not necessarily produce strong leader suppression, and vice versa. These landscapes therefore provide the broader treatment context for the *R*_*x*_*β* + *R*_*x*_*δ* combination highlighted in Fig. 4.

**Figure S6:**
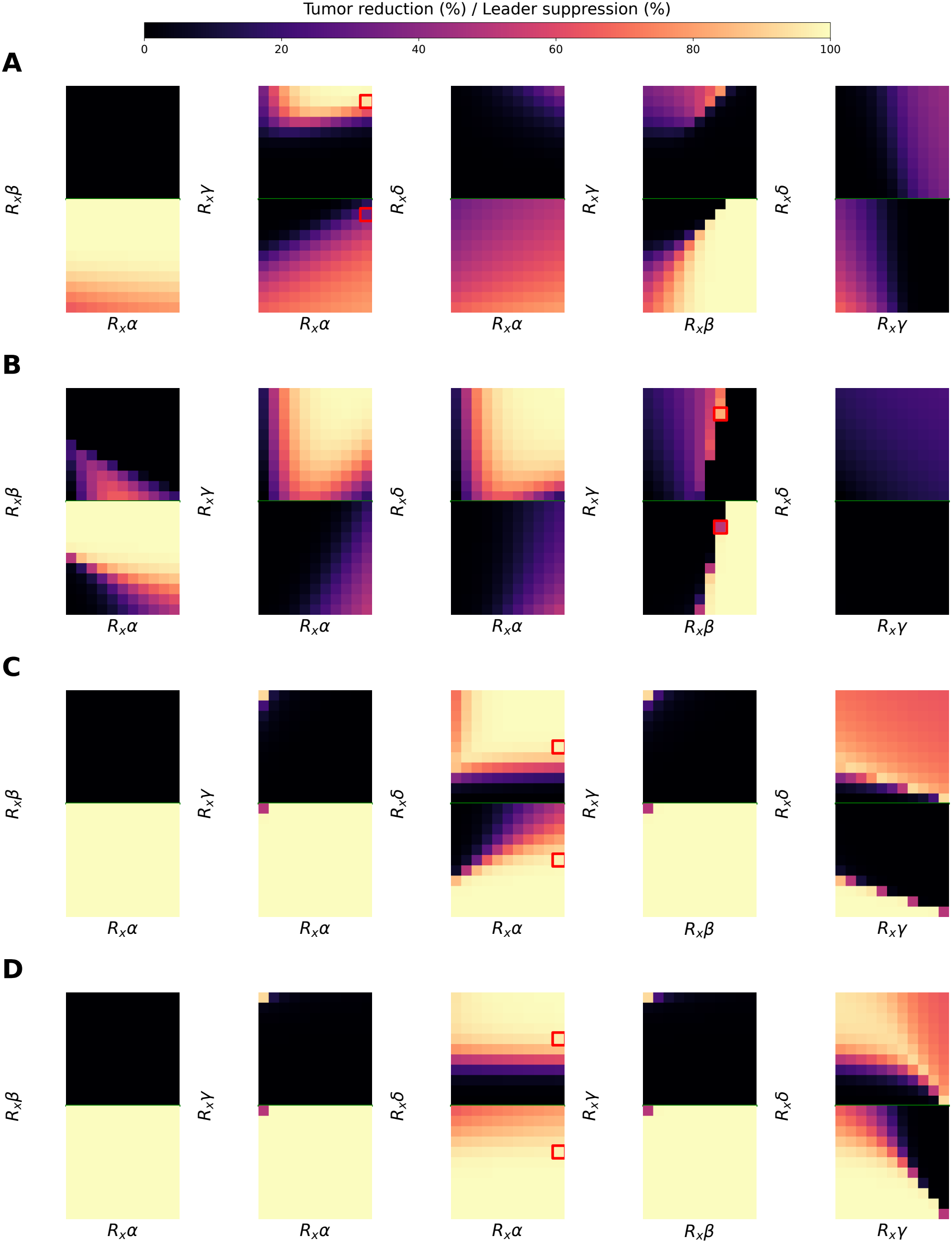
Pairwise combination-treatment landscapes at *T* = 30 days reveal the effect of population saturation on long-horizon treatment assessment. The five pairwise payoff perturbations not shown in Fig. 4 are evaluated at *T* = 30 days for **A**, Snowdrift; **B**, Harmony; **C**, Coordination; and **D**, Prisoner’s Dilemma, using the same dose ranges and model parameters as in Supplementary Fig. S5. For each treatment pair, the upper heatmap shows tumor reduction *R*_*N*_ (*T*), and the lower heatmap shows leader suppression *S*_*L*_(*T*) = 1 *− x*(*T*). Red open squares identify dose combinations maximizing *J* (*T*). Relative to *T* = 15, the tumor-reduction landscapes show reduced contrast because both treated and untreated populations increasingly approach the common carrying capacity *K*. This compression reflects the finite-time definition of *R*_*N*_ (*T*), rather than cessation of the continuously applied perturbation. In contrast, the leader-suppression patterns are more persistent, although density-dependent slowing near *K* can arrest further compositional change. Thus, comparison with Supplementary Fig. S5 demonstrates that the magnitude of apparent tumor reduction is strongly horizon-dependent, while the ecological consequences of payoff perturbation can persist over longer times.

**Figure S7:**
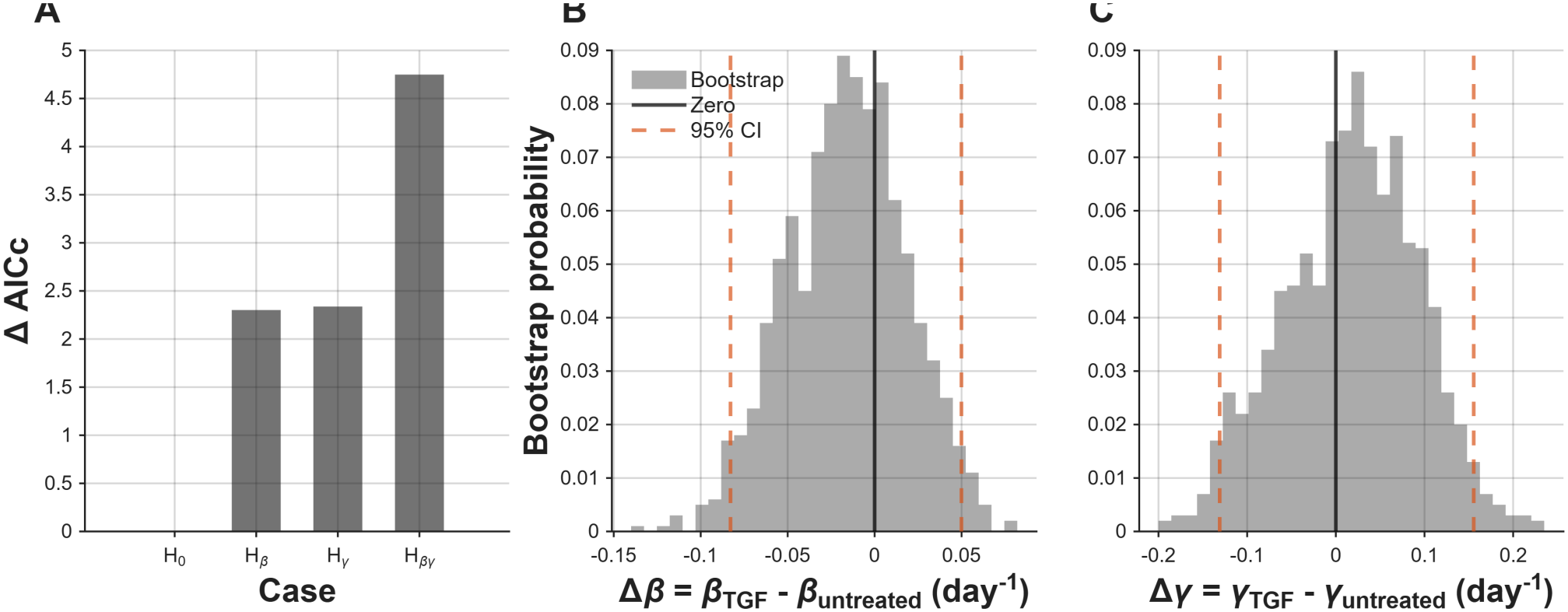
Fits of the four cases for the effect of TGF-*β*1 on the leader–follower interactions. The co-culture model was fitted jointly to all six co-cultures under four cases: *β* and *γ* shared by both conditions (*H*_0_, black), only *β* differs between conditions (*H*_*β*_, blue), only *γ* differs (*H*_*γ*_, orange), and both differ (*H*_*βγ*_, purple), with *α* and *δ* fixed from the monoculture fits. **A-B** Leader fraction *x*(*t*) and **C-D** total cell population *N/N*_0_ (logarithmic y-axis) in co-cultures seeded at 1:1 (solid lines, circles), 1:2 (dashed lines, squares) and 1:5 (dotted lines, triangles) leader:follower, without (A, C) and with (B, D) TGF-*β*1. Symbols show the measurements (one replicate per ratio); lines show the best fit of each case, drawn with decreasing width from *H*_0_ to *H*_*βγ*_ so that overlapping fits remain visible. The four fits are nearly indistinguishable: across all co-cultures and time points they differ by at most 0.005 in leader fraction and 1.5% in total population, and their weighted fitting errors range only from 4.89 to 4.90. Allowing the interactions to depend on TGF-*β*1 therefore does not visibly improve the description of the data, consistent with the selection of *H*_0_ (Supplementary Fig. S8). Parameter values are given in Table 3.

**Figure S8:**
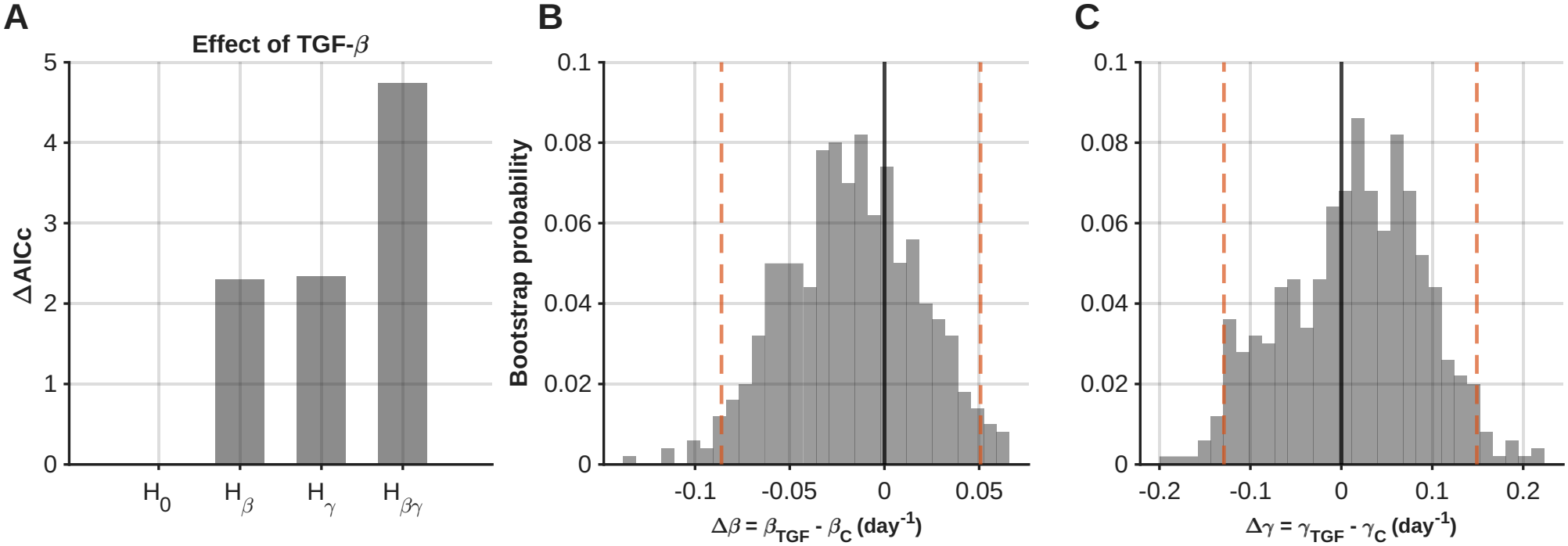
No detectable effect of TGF-*β*1 on the interaction parameters. The co-culture model was fitted jointly to all three seeding ratios under four cases: *β* and *γ* the same in both conditions (*H*_0_), only *β* changes (*H*_*β*_), only *γ* changes (*H*_*γ*_), or both change (*H*_*βγ*_). (A) ΔAICc relative to the best model (*H*_0_). (B, C) Residual-bootstrap distributions (*B* = 1000) of the TGF-*β*1 effects Δ*β* = *β*_TGF_ *− β*_untreated_ and Δ*γ* = *γ*_TGF_ *− γ*_untreated_ under *H*_*βγ*_. Dashed lines: 95% CI; solid line: zero. Both CIs include zero (Δ*β*: [*−*0.083, 0.050]; Δ*γ*: [*−*0.131, 0.156] day^*−*1^).

**Figure S9:**
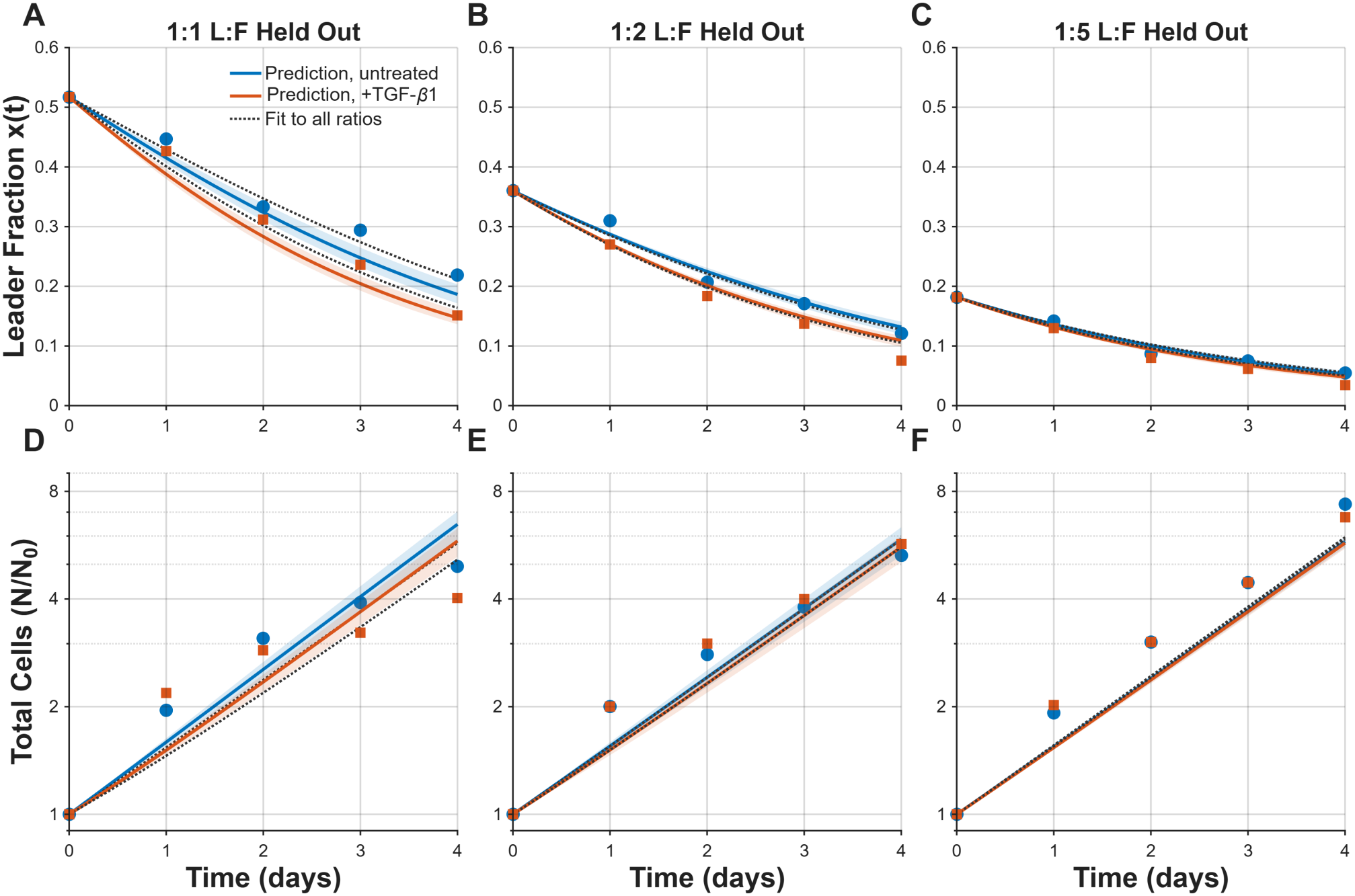
Leave-one-ratio-out prediction. The model (*H*_0_) was fitted to two seeding ratios and used to predict the third (columns: held-out ratio). (A–C) Leader fraction and (D–F) total cell number *N/N*_0_ for the untreated (blue) and +TGF-*β*1 (orange) conditions. Solid lines: predictions; shaded areas: 95% bootstrap prediction bands; symbols: held-out data; dotted lines: fit to all ratios (Fig. 5). Weighted SSE of the prediction vs. the fit to all ratios: 3.74 vs. 1.82 (1:1), 0.90 vs. 0.86 (1:2) and 2.71 vs. 2.23 (1:5 leader:follower). Each fold preserved the Prisoner’s Dilemma classification, with (*β, γ*) = (0.128, 0.897), (0.135, 0.756) and (0.102, 0.714) day^*−*1^ when the 1:1, 1:2 and 1:5 ratios, respectively, were held out.

**Figure S10:**
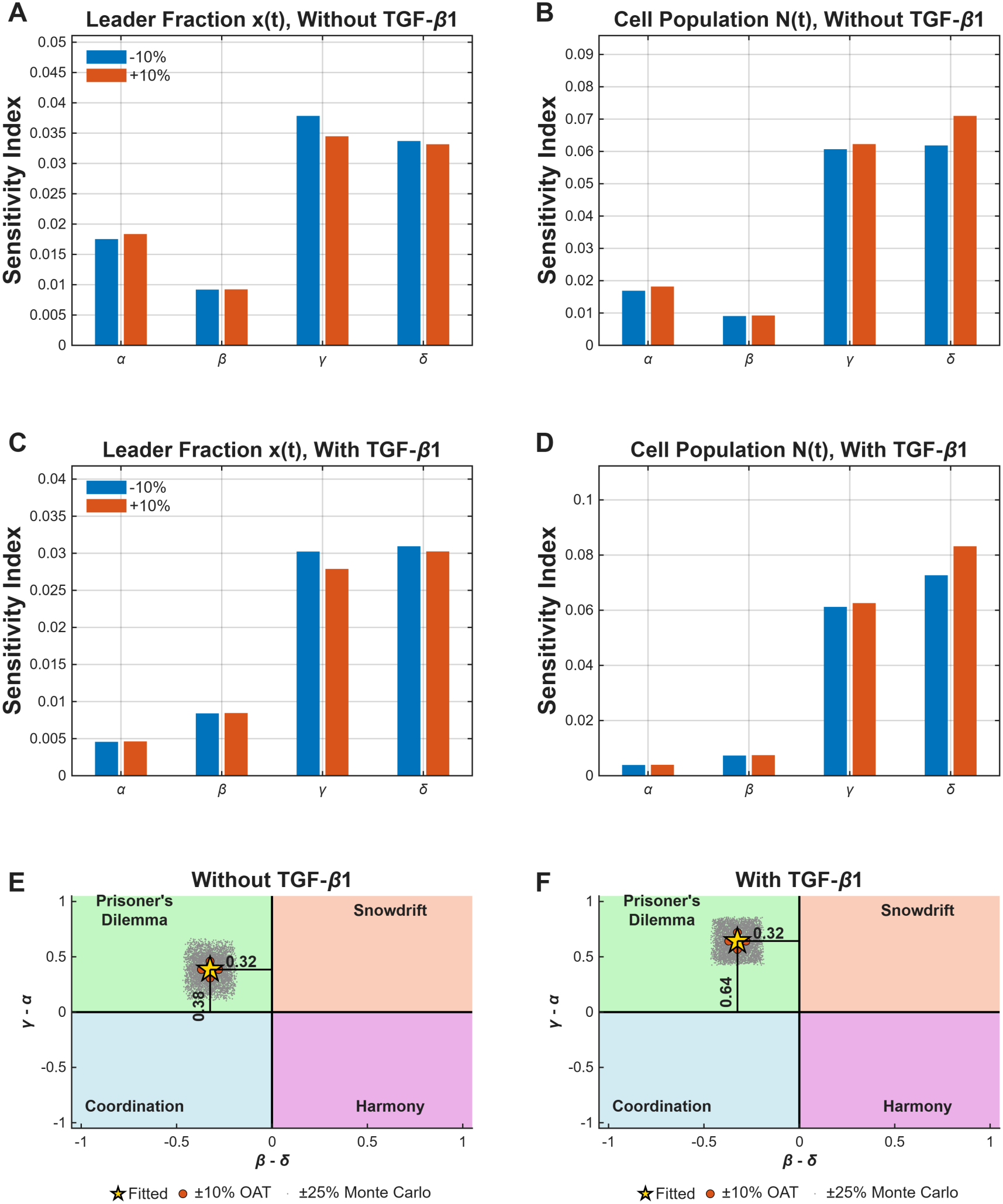
Sensitivity of leader fraction and cell population to payoff-parameter perturbations, and robustness of the game classification in the calibrated H1299 system. A–D. Local one-at-a-time sensitivity analysis, in which each fitted payoff parameter was perturbed by *±*10% while the other parameters were held fixed, starting from the 1:1 leader:follower co-culture. **A**. Leader fraction *x*(*t*) and **B**. total cell population *N* (*t*) in the absence of TGF-*β*1. **C**. Leader fraction and **D**. total cell population in the presence of TGF-*β*1. In both conditions, *γ* and *δ* are the most influential parameters for the leader fraction, and *δ* is the most influential parameter for the cell population, consistent with their roles in determining follower fitness in a follower-dominated regime. **E–F**. Robustness of the inferred game regime in the (*β − δ, γ − α*) plane for the untreated condition (**E**) and the TGF-*β*1-treated condition (**F**). The distance of the fitted system from each axis measures how far the classification is from changing. Gold stars mark the fitted parameters; orange circles represent the *±*10% one-at-a-time perturbations shown in A–D; gray points represent a Monte Carlo sample (*n* = 4000) generated by varying all four parameters jointly within *±*25% of their fitted values. Black segments indicate the distance to each regime boundary. Both fitted systems lie in the Prisoner’s Dilemma quadrant, and every perturbation considered remains within this regime. For the untreated condition, the nearest boundary requires a symmetric perturbation of 33.6%, with *γ > α* as the limiting constraint; the corresponding distance for *β < δ* is 56.8%. Under TGF-*β*1 treatment, the nearest boundary requires a perturbation of 56.8%, with *β < δ* becoming the limiting constraint; the corresponding distance for *γ > α* is 72.6%. Because *β, γ* and *δ* are shared by both conditions, *β − δ* is the same (*−*0.32) with and without TGF-*β*1, whereas the TGF-*β*1-induced reduction in *α* increases *γ − α* from 0.38 to 0.64. TGF-*β*1 therefore moves the system farther into the Prisoner’s Dilemma quadrant rather than toward a regime boundary, and the qualitative game classification is robust to the full parameter uncertainty estimated from the fit including the first day (see the main text for the fit excluding it).

**Figure S11:**
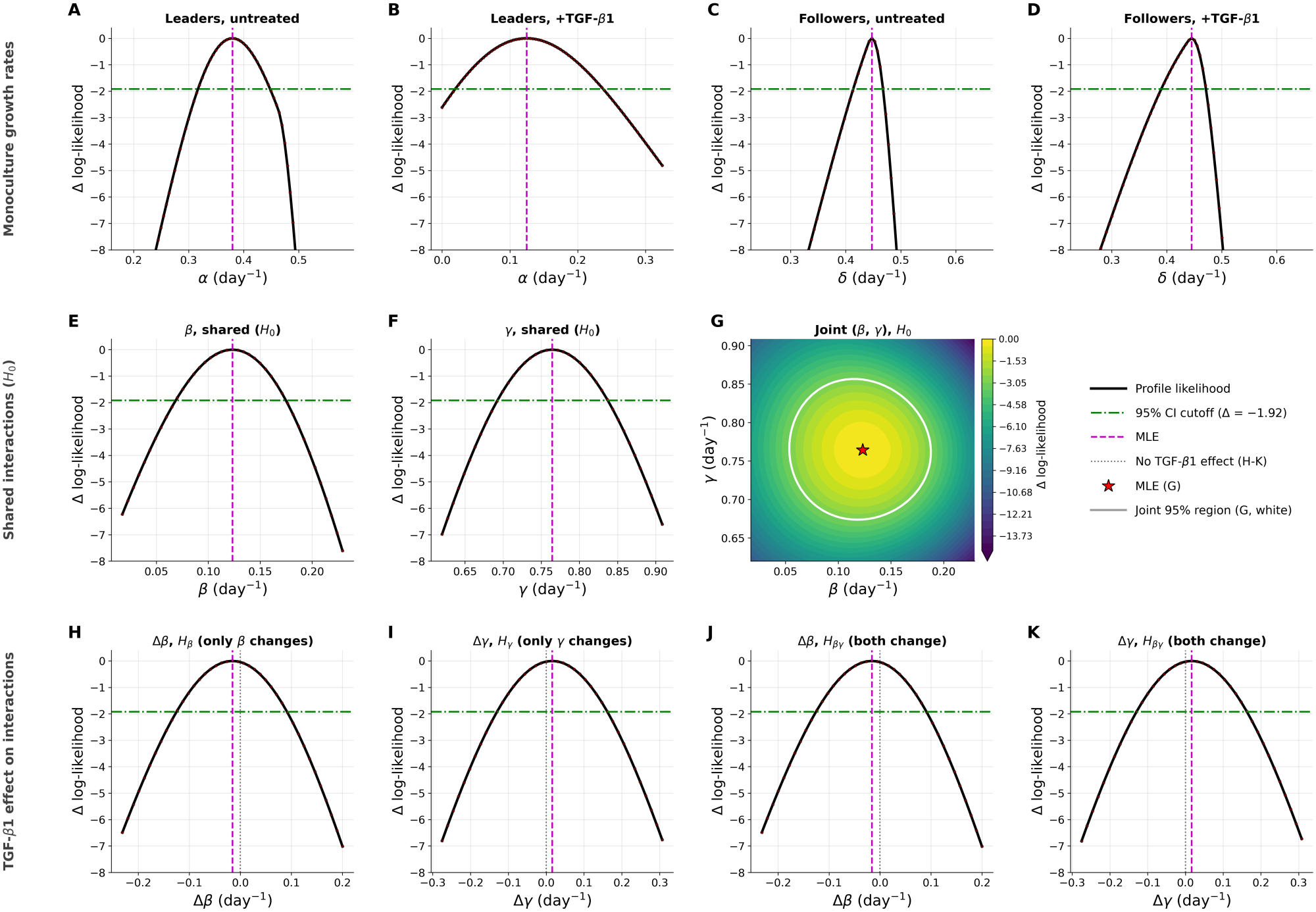
Profile-likelihood analysis supports practical identifiability of the fitted payoff parameters. Profile likelihoods were computed for each parameter by fixing it over a range of values while re-optimizing the remaining free parameters. **A–D** Monoculture growth rates: leader growth rate *α* without (A) and with (B) TGF-*β*1, and follower growth rate *δ* without (C) and with (D) TGF-*β*1. The initial size *Y*_0_ was re-optimized within the range of the normalized data; kinks in the profiles occur where *Y*_0_ reaches this bound. **E–G** Interaction parameters shared by both conditions (case *H*_0_), from the joint fit of all six co-cultures (1:1, 1:2 and 1:5 leader:follower, with and without TGF-*β*1) to the leader fraction and total cell population, with *α* and *δ* fixed from the monoculture fits and initial conditions fixed to the data. Profiles of *β* (E) and *γ* (F), and the joint log-likelihood surface of (*β, γ*) (G), where the red star marks the maximum-likelihood estimate and the white contour the joint 95% confidence region. **H–K** TGF-*β*1-induced changes in the interaction parameters, Δ*β* = *β*_TGF_ *− β*_untreated_ and Δ*γ* = *γ*_TGF_ *− γ*_untreated_, under the three alternative cases: only *β* changes (*H*_*β*_; H), only *γ* changes (*H*_*γ*_; I), and both change (*H*_*βγ*_; J, K). The dotted vertical line marks zero, i.e. no effect of TGF-*β*1. In the profile panels, the vertical magenta line denotes the maximum-likelihood estimate, and the horizontal green line the 95% confidence threshold 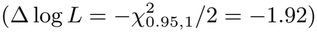; confidence intervals are given by the intersections of the profile with this threshold. All six parameters (*α* and *δ* in both conditions, and the shared *β* and *γ*) have well-defined maxima and bounded confidence intervals, supporting their practical identifiability. In H–K, every confidence interval contains zero: the data do not require TGF-*β*1 to change *β* or *γ*, consistent with the selection of *H*_0_.

